# Post-fire soil viral communities follow trait-based recovery trajectories with consequences for nitrogen cycling

**DOI:** 10.64898/2026.11.29.770030

**Authors:** Luke S. Hillary, Basubi Binti Zhilik, Kenneth M. Czapla, Maria E. Ordoñez, Steven D. Allison, Michael J. Wilkins, Peter M. Homyak, Sydney I. Glassman, Joanne B. Emerson

## Abstract

Wildfire disrupts soil microbial ecosystems through rapid thermal mortality and altered biogeochemistry, yet how viral communities respond, recover, and impact other biota remains poorly understood. We burned chaparral soils in replicated pyrocosms at two fire intensities and tracked communities of DNA and RNA viruses alongside their prokaryotic and fungal hosts across 17 weeks of post-fire succession. DNA viromes were sampled at 0-5 and 5-10 cm, RNA viromes at the surface only. Richness of DNA viruses recovered within 5 weeks at low intensity and 7 weeks at high intensity, driven by pyrophilous phages associated with fire-tolerant hosts, while phages predicted to infect fire-sensitive guilds showed suppression that scaled with fire intensity. Losses in DNA viral richness were also buffered at 5-10 cm relative to the surface.

Viruses predicted to infect nitrifier and denitrifier guilds followed contrasting successional trajectories. RNA viromes destabilized post-fire, reflecting fungal mortality and reduced mycoviral transmission, rather than direct sensitivity to fire. Post-fire viral fate is thus governed by host life-history and transmission biology, extending trait-based ecological frameworks into the viral domain with consequences for biogeochemical cycling.

**Highlights:**

- Post-fire richness of DNA viruses recovered within 5–7 weeks, despite sustained suppression of prokaryotic and fungal diversity
- Key viral response trajectories were governed by presumed host life-history traits rather than fire intensity alone
- Viruses of nitrifier and denitrifier guilds followed contrasting post-fire successional trajectories
- RNA viromes destabilized post-fire, likely due to fungal mortality and reduced mycoviral transmission, rather than direct fire sensitivity

## Introduction

Extreme wildfires increased 2.2-fold from 2003–2023 and are expected to continue expanding in intensity, frequency, and distribution, threatening both fragile and fire-adapted ecosystems^1,2^. These events impose rapid thermal shocks on soil ecosystems, triggering extensive biogeochemical disruption through the combustion of organic matter, volatilization of nutrients, and widespread mortality across microbial trophic levels^3,4^. While post-wildfire soils undergo rapid successional dynamics dominated by pyrophilous bacteria and fungi^5^, recent studies have demonstrated that soil viral communities also respond dynamically to fire, with community composition and virus-host interactions shifting in a fire intensity-dependent manner^6–8^. Viruses are integral members of the soil food web, driving microbial mortality, nutrient mineralization, and organic matter retention through viral predation and modulation of host metabolism^9–12^. Fire-driven shifts in viral communities can therefore reshape post-fire microbiomes and biogeochemical recovery, but their mechanisms and consequences remain uncharacterized. Post-fire microbial mortality releases a pulse of ammonium from organic matter mineralization and microbial necromass production^13^. This disrupts soil nitrogen cycling, with recovery N-transformation rates dependent on the re-establishment of functionally distinct guilds^14^. Denitrifiers, including fast-growing heterotrophs and spore-forming taxa, can recover via germination from heat-resistant endospores or recolonization from thermal refugia, whereas nitrifiers are slower-growing and fire-sensitive, making their recovery trajectories inherently more vulnerable to fire intensity^15^. Viral predation on N-cycling prokaryotes is a dynamic feature of soil ecosystems, with viral abundance closely coupled to nitrifier host growth and niche differentiation^16^. How fire intensity shapes the coupling between viral predation and N-cycling guild recovery therefore remains an open question.

While most soil viral ecology studies have focused on DNA bacteriophages infecting prokaryotes, soil viral communities also include a diverse RNA virosphere that likely primarily infects eukaryotic hosts. RNA viral communities are increasingly recognized as abundant and dynamic components of soil ecosystems, responding to environmental management and seasonal change in both agricultural and natural (less intensively managed) systems ^17–20^. Unlike bacteriophages, which produce free viral particles (virions) transmissible through the environment, the dominant soil RNA viruses are presumably mycoviruses, thought to propagate primarily through hyphal fusion (horizontal transmission) and sporulation (vertical transmission), with the extracellular viral fraction potentially reflecting passive release from decaying host cells rather than active virion-mediated transmission^21–23^. Fire-induced host mortality would be expected to disrupt mycoviral transmission disproportionately because fungi are generally more sensitive to fire than bacteria^5,24^, yet whether this occurs at the ecosystem scale remains untested. To resolve virus-host dynamics during post-fire successional recovery, we conducted a 17-week pyrocosm experiment using soils from chaparral, a Mediterranean-climate shrubland where recurrent wildfire has, selected for post-fire survival traits. The pyrocosm design^25^ applied controlled, replicated fire intensities to homogenized soil, thereby isolating the effect of fire intensity on survival and minimized the spatial heterogeneity that obscures temporal succession in field-based studies^6,7^. We simultaneously characterized DNA and RNA viral communities alongside their prokaryotic and fungal hosts at 5 and 10 cm. Because fire intensity was expected to act as the dominant selective filter on viral and microbial communities, we hypothesized that (i) DNA viral succession tracks host recovery; (ii) RNA viral communities would follow trajectories distinct from those of DNA viruses, reflecting mycoviral dependence on host hyphal network integrity rather than extracellular virion-mediated reinfection; and (iii) DNA viruses predicted to infect key prokaryotic N-cycling guilds follow the post-fire trajectories of those guilds.

## Results

To assess post-fire viral community succession, we conducted a 17-week pyrocosm experiment using homogenized chaparral soil at low and high fire intensity treatments, with unburned and pre-burn controls. DNA and RNA viral communities were tracked alongside prokaryotic and fungal community profiling to contextualize viral dynamics (Supplementary Figure S1-3, Supplementary Table S1-2). Peak soil temperatures at 5 cm reached approximately 130 °C under low intensity and 230 °C under high intensity, falling to 65 °C and 90 °C at 10 cm, with surface temperatures estimated by extrapolation to have reached approximately 270 °C and 550 °C. Three of the four intensity-depth combinations exceeded 65°C for over two hours, with low-intensity at 10 cm remaining above this threshold for a median of 49 minutes (Supplementary Figure S2). These temperatures likely drive substantial, though variable, mortality across bacteria, fungi, and viruses ^26,27^.

We recovered 75,279 DNA viral operational taxonomic units (vOTUs), 8,890 RNA vOTUs, 16,127 prokaryotic Amplicon Sequence Variants (ASVs), and 3,367 fungal ASVs (Supplementary Figure S3). RNA viral communities were sequenced from 0-5 cm surface samples only, so depth comparisons were not possible for the RNA viromes.

### Fire drove concordant community restructuring across soil biota in post-fire chaparral pyrocosms

To compare richness recovery across community types while isolating the effects of fire from post-fire watering, we calculated log response ratios (lnRR) between burned and unburned pyrocosms and modeled temporal dynamics using generalized additive models (GAMs, Figure 1A,

**Figure 1.**
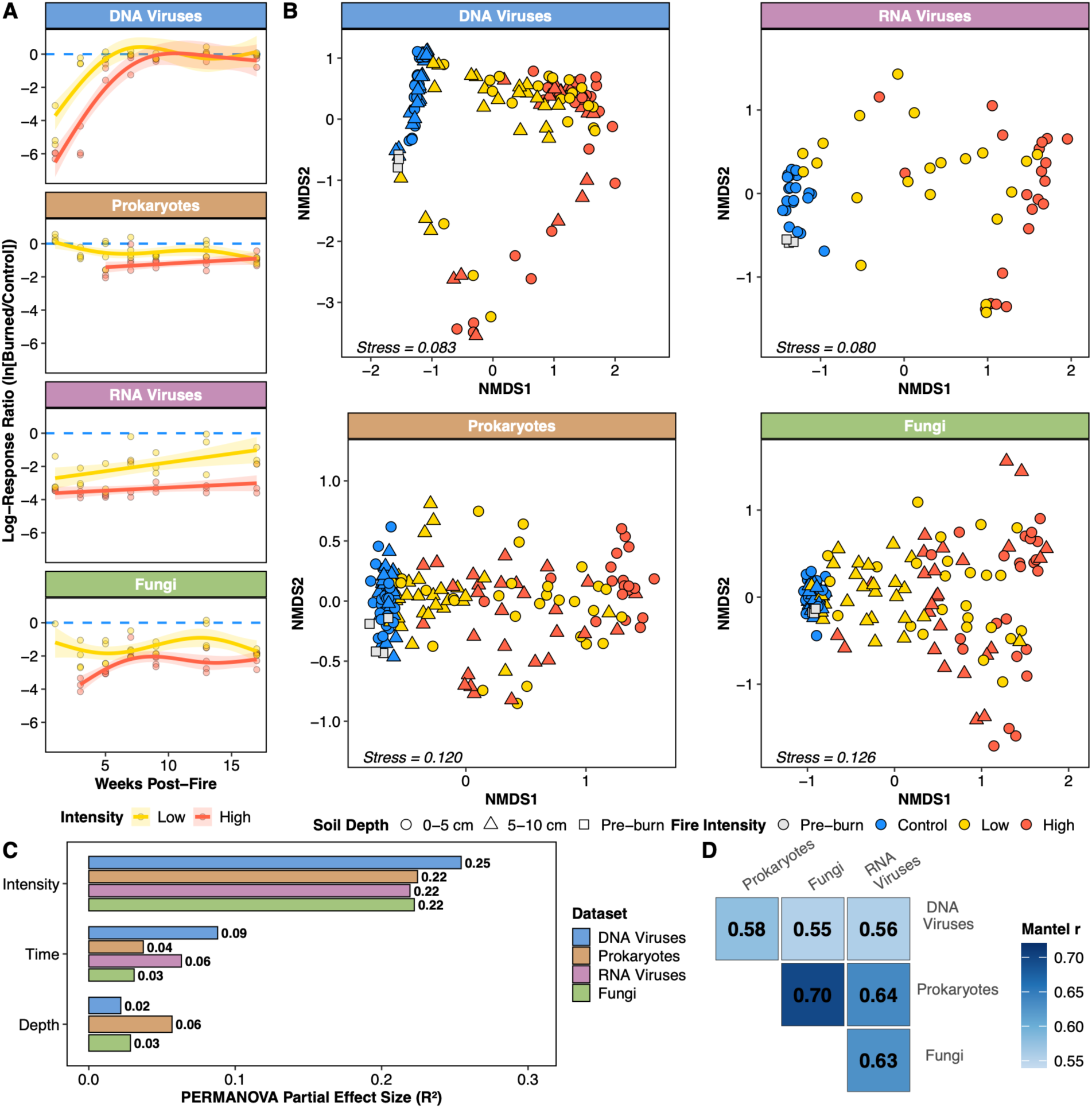
Fire significantly alters community structure across DNA and RNA viruses and their microbial hosts. (A) Temporal changes in alpha diversity (observed richness) across DNA viruses, prokaryotes, RNA viruses and fungi depicted as the response ratio compared to the control (unburned) samples at the same time point (0-5 cm samples only). Solid lines represent Generalized Additive Models (GAMs) of the mean trends for each fire intensity group, ribbon represents 95% confidence intervals. (B) Non-metric multidimensional scaling (NMDS) plots based on Bray-Curtis dissimilarities, illustrating community divergence following fire. Colors correspond to fire intensity, shapes show soil depth or pre-burn soils, with the same homogenized pre-burn soils applied throughout all pyrocosms (all depths). (C) PERMANOVA partial effect sizes (R^2^) quantifying the relative influence of fire intensity, time, and soil depth on community variance across the four groups. RNA viral communities were sequenced from 0-5 cm depth only and are excluded from depth-stratified analyses. (D) Mantel correlation matrix showing the degree of community synchrony (r) between the DNA viral, RNA viral, prokaryotic, and fungal communities. All correlations are significant at p = 0.001.

Supplementary Table S4-5). Fire universally suppressed richness across all four community types (prokaryotes, fungi, DNA viruses and RNA viruses, p < 0.001), yet magnitudes and trajectories diverged sharply between viromes and their presumed hosts. Prokaryotic and fungal richness were more strongly suppressed under high- than low-intensity fire (GAM estimated lnRR differences, high vs low: prokaryotes −0.40 ± 0.094; fungi: −1.10 ± 0.14; estimate ± SE; both p < 0.001; Supplementary Table S4). In contrast, DNA virome richness, reflecting mostly prokaryotic viruses, showed the steepest initial decline, falling by 99.8% at high and 99.0% at low intensity at one week (lnRR = −6.1 ± 0.21 and −4.6 ± 1.3, Supplementary Table S5) but rapidly returned to control (unburned) levels within 5 weeks at low intensity and 7 weeks at high intensity. The RNA virome, reflecting mostly mycoviruses, fell less steeply, by 97% at high and 93% at low intensity. RNA viral community richness increased towards control levels under low-intensity fire (GAM temporal smooth, p = 0.005) but showed no significant temporal trend under high-intensity fire (p = 0.24; Supplementary Table S5). Subsurface soils (5–10 cm) showed significantly weaker richness suppression in prokaryotic, fungal and DNA viral communities, consistent with a belowground fire refuge, with fungi exhibiting the strongest buffering effect (GAM depth coefficients: DNA viruses 0.51, prokaryotes 0.57, fungi 0.82, p ≤ 0.004 for all; Supplementary Figure S4; Supplementary Table S4). Prokaryotic and fungal richness responses to fire intensity and soil depth in this experiment are reported in full elsewhere^28^.

To assess whether and how fire-driven richness loss was accompanied by broader compositional restructuring, we next compared NMDS ordinations of Bray-Curtis dissimilarity matrices (and their underlying PERMANOVA statistics) across all four community types. Fire intensity was the dominant driver of compositional beta-diversity for all biota, substantially exceeding sampling time point and soil depth (PERMANOVA partial R² = 0.22–0.25, ≤0.09 for time and ≤0.06 for depth, p = 0.001 for all; Figure 1B–C). Mantel tests confirmed that compositional trajectories were significantly coupled across all six pairwise community comparisons (r = 0.55– 0.70, p = 0.001 for all; Figure 1D). Coupling was strongest between prokaryotic and fungal communities (r = 0.70) and weakest among viral communities and between viruses and their presumed hosts (r = 0.55–0.64). This likely reflects the influence of host dynamics on viral communities, in addition to direct viral responses to abiotic factors such as temperature. Temporal turnover rates revealed a three-phase successional structure for DNA viral, prokaryotic and fungal communities: initial collapse, rapid reorganization between weeks 1-9, and broad stabilization by weeks 9-13, with DNA viral communities stabilizing earlier than their prokaryotic hosts. RNA viral communities did not follow this pattern, showing no stabilization by week 17 under high-intensity fire (Supplementary Figure S5). Post-fire viral communities therefore do not simply track their hosts. DNA viral communities stabilized ahead of them while RNA viral communities had not stabilized by the end of the experiment, so viral dynamics cannot be fully predicted from host community data alone.

### Divergent phage-host dynamics emerged across bacterial phyla following fire

The concordant community-wide shift after fire was accompanied by different virus-host response dynamics across host phyla. To assess the impact of increasing fire intensity on DNA virus-host dynamics, we performed differential prevalence analysis on vOTUs and grouped their responses by predicted host phylum (Figure 2A). Host predictions were obtained for 10,811 vOTUs and were almost entirely bacterial, with 39 (0.4%) assigned to archaeal hosts. We grouped viruses and hosts at phylum level as traits governing post-fire viral survival, including endospore formation and thermotolerance, are phylogenetically conserved among soil bacteria^29^, and because host predictions were available for only 14% of all DNA vOTUs, leaving analyses at finer taxonomic groupings underpowered. Across host phyla with at least 10 predicted vOTUs, viruses partitioned into fire-sensitive and fire-enriched guilds (with significant negative or positive effect sizes, respectively), though no host phylum contained exclusively one viral guild category. Host phyla varied considerably in the balance of phages within these two guilds: predicted *Pseudomonadota*-infecting phages showed a near-even distribution of fire sensitivity and enrichment, while *Bacillota* and *Myxococcota* phages were strongly skewed toward fire-enrichment and fire-suppression, respectively.

**Figure 2.**
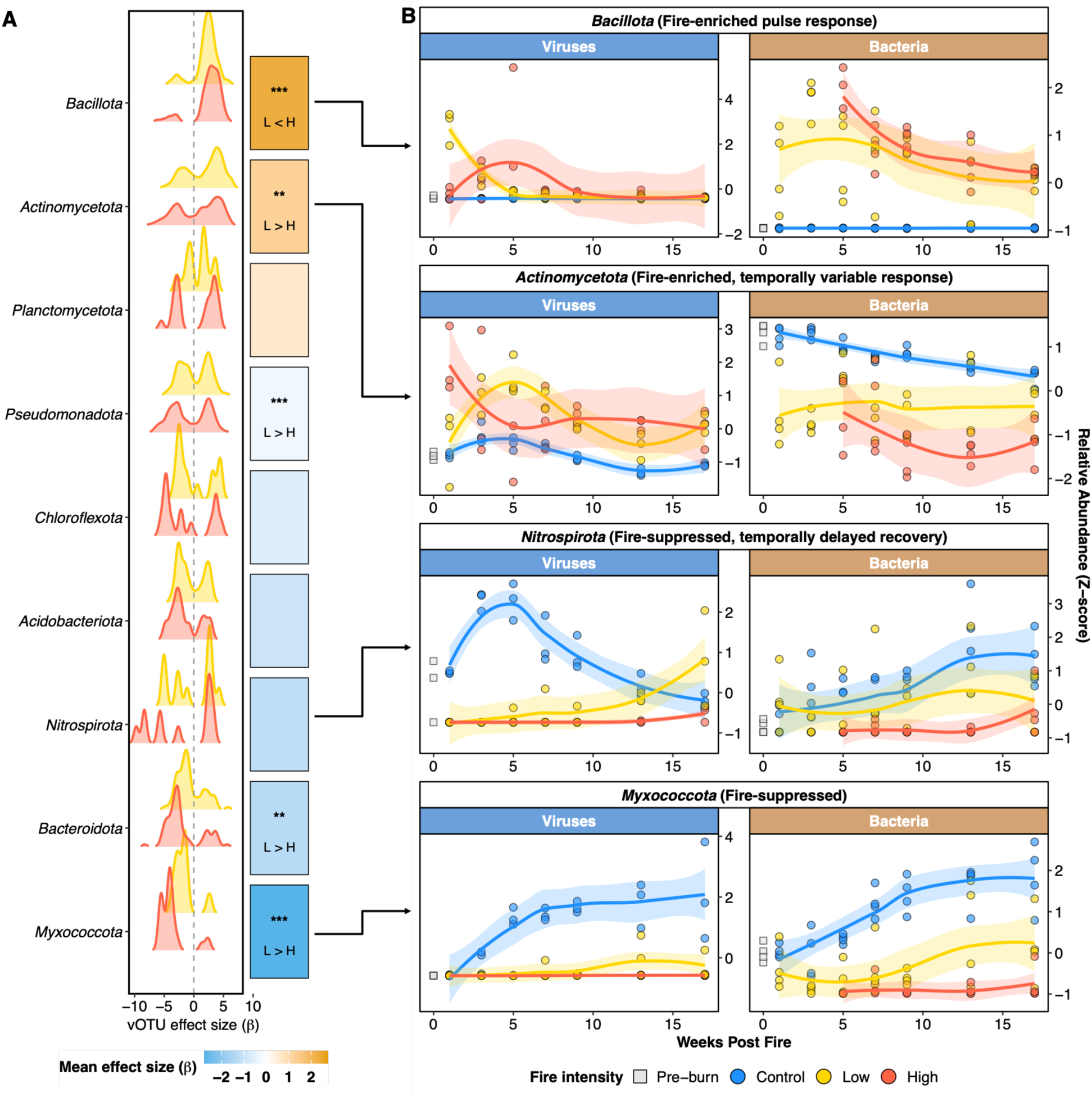
Fire-driven successional patterns in virus-host responses. (A) Ridgeline plots showing the distribution of differential prevalence effect sizes (β) for vOTUs between burned and control pyrocosms, grouped by predicted host phylum (for all host phyla with ≥10 vOTUs) and colored by fire intensity (Low: yellow, High: red). Tiles indicate mean effect size (β), with color scale ranging from blue (negative, fire-suppressed) to orange (positive, fire-enriched). Where mean effect sizes differed significantly between Low- and High-intensity pyrocosms, tiles are annotated with the direction of difference (L > H or L < H) and significance level (*p < 0.05, **p < 0.01, ***p < 0.001). (B) Temporal trajectories of Z-score normalized summed relative abundances for viruses (vOTUs) by predicted host phylum and for their bacterial hosts across four phyla illustrating a range of ecological response trajectories. Trajectory labels (tops of graphs) first indicate the viral fire response (enriched or suppressed) and second, if applicable, the temporal trajectory pattern of the response, as follows: *Bacillota* (Fire-enriched pulse response), exhibiting immediate post-fire viral blooms that rapidly declined, similar to host dynamics; *Actinomycetota* (Fire-enriched, temporally variable response), characterized by intensity-dependent temporal shifts in viral peak abundance relative to host; *Nitrospirota* (Fire-suppressed, temporally delayed recovery), showing a fire-suppressed response for viruses and hosts (strongest for hosts at high intensity) but with largely decoupled successional trajectories, even under burned and control conditions; and *Myxococcota* (Fire-suppressed), exhibiting persistent low detection of both viruses and hosts under burned conditions and similar response trajectories for both. Solid lines represent LOESS regressions with shaded 95% confidence intervals. Color indicates fire intensity.

Putative *Bacillota* phages showed a boom-bust pattern, peaking at one week post-fire in low-intensity pyrocosms and after five weeks under high-intensity, before declining to near-baseline levels (Figure 2B). This pulsed response preceded a gradual decline of *Bacillota* ASV summed elative abundances at both intensities, consistent with top-down viral regulation of recovering host populations. Mean effect sizes were significantly higher under high-intensity (low < high, p < 0.001), indicating that greater fire intensity amplified *Bacillota* phage enrichment. Together, these results are consistent with Bacillota phage population survival by way of genome preservation (e.g., via lysogeny) inside spore-forming hosts, followed by increasing viral predation and host declines.

Despite also being spore formers, phages predicted to infect *Actinomycetota* displayed the opposite intensity-dependent pattern (but the same general fire-enriched trend), peaking at one week post-fire under high-intensity and five weeks under low-intensity. Mean effect sizes were significantly greater under low-intensity (high < low, p < 0.01), suggesting a fire intensity threshold above which *Actinomycetota*-phage enrichment was curtailed. Enrichment occurred despite bacterial host ASV relative abundances remaining suppressed relative to controls throughout. This decoupling from host abundance is distinct from the host-coupled dynamics observed in *Bacillota* and inconsistent with density-dependent amplification as the primary driver of *Actinomycetota* phage enrichment. Fire enrichment in this host phylum therefore points to zions from outside the surface soil community (e.g., from subsurface refugia) and/or responses to host physiology (e.g., increased activity) not detectable in total DNA.

Phages predicted to infect *Nitrospirota* and *Myxococcota* showed markedly lower relative abundances in burned than control pyrocosms, indicating fire suppression (Figure 2B). In unburned soils, putative *Nitrospirota*-phage relative abundances peaked before their hosts, consistent with top-down viral regulation under ambient conditions, whereas predicted *Myxococcota*-phages and hosts increased in parallel. Under burned conditions, both phage and host relative abundances remained substantially suppressed relative to controls throughout most of the experiment, with phage trajectories following those of their hosts in both phyla. Recovery was strongly intensity-dependent. Under high intensity, predicted *Nitrospirota* phages and hosts showed little recovery, with both reappearing only at week 17. Under low-intensity fire, patterns were more variable between replicates, but *Nitrospirota* relative abundances generally increased around week 7 and those of their phages around week 9, with phage relative abundances exceeding controls by week 17. Putative *Myxococcota* phages followed their hosts under low-intensity fire, but showed no increase under high intensity, even as host relative abundance began to rise at week 17. In both phyla, phage suppression and recovery patterns corresponded to those of their hosts, rather than an independent, phage-specific response.

To further explore phage-host dynamics of putative spore-forming *Bacillota* and *Actinomycetota*, we examined vOTU-scale detection overlap across treatments (Supplementary Figure S6). Fire-enriched *Bacillota* vOTUs were detected exclusively in burned pyrocosms, identifying them as strongly pyrophilous, with their replication apparently contingent on fire-induced shifts in host and/or soil conditions. *Actinomycetota* phages displayed a weaker pyrophilous signature, with a subset detectable under ambient conditions but further enriched by fire. Phage lifestyle composition differed significantly across these host phyla and fire intensity treatments (PERMANOVA, both p ≤ 0.009). Predicted temperate phages (capable of lysogeny via phage genome integration into host genomes) comprised 30–38% of fire-enriched *Bacillota* phage relative abundances across burned treatments, suggesting substantial prophage induction post-fire in these hosts, with spore-forming capacity, relative to only 18-20% temperate phage relative abundance for putative *Actinomycetota* phages. Fire-enriched *Actinomycetota* phages were correspondingly more often predicted to be virulent (an exclusively lytic replication strategy), at 42–43% relative abundance, compared to 23-25% for putative *Bacillota* phages), consistent with seeding from refugia (*e.g.*, from deeper soils more buffered from fire effects), rather than induction. These detection and lifestyle patterns indicate two distinct viral routes to enrichment: induction via surviving hosts and introduction of virions from regions outside the burned surface soil.

### Viral dynamics within nitrogen-cycling prokaryotic host guilds showed contrasting post-fire responses

To assess virus-host dynamics within nitrogen-cycling guilds, we assigned prokaryotic taxa to putative nitrifier and denitrifier guilds using FAPROTAX^30^, a curated database linking prokaryotic taxa to experimentally validated functional guilds, and we assigned their predicted viruses to the same guilds (Figure 3C). In burned pyrocosms, predicted nitrifier virus relative abundances increased between weeks 13 and 17 (Figure 3C). This increase occurred while the relative abundance of the predicted nitrifier host guild remained below controls, particularly under high-intensity fire.

**Figure 3.**
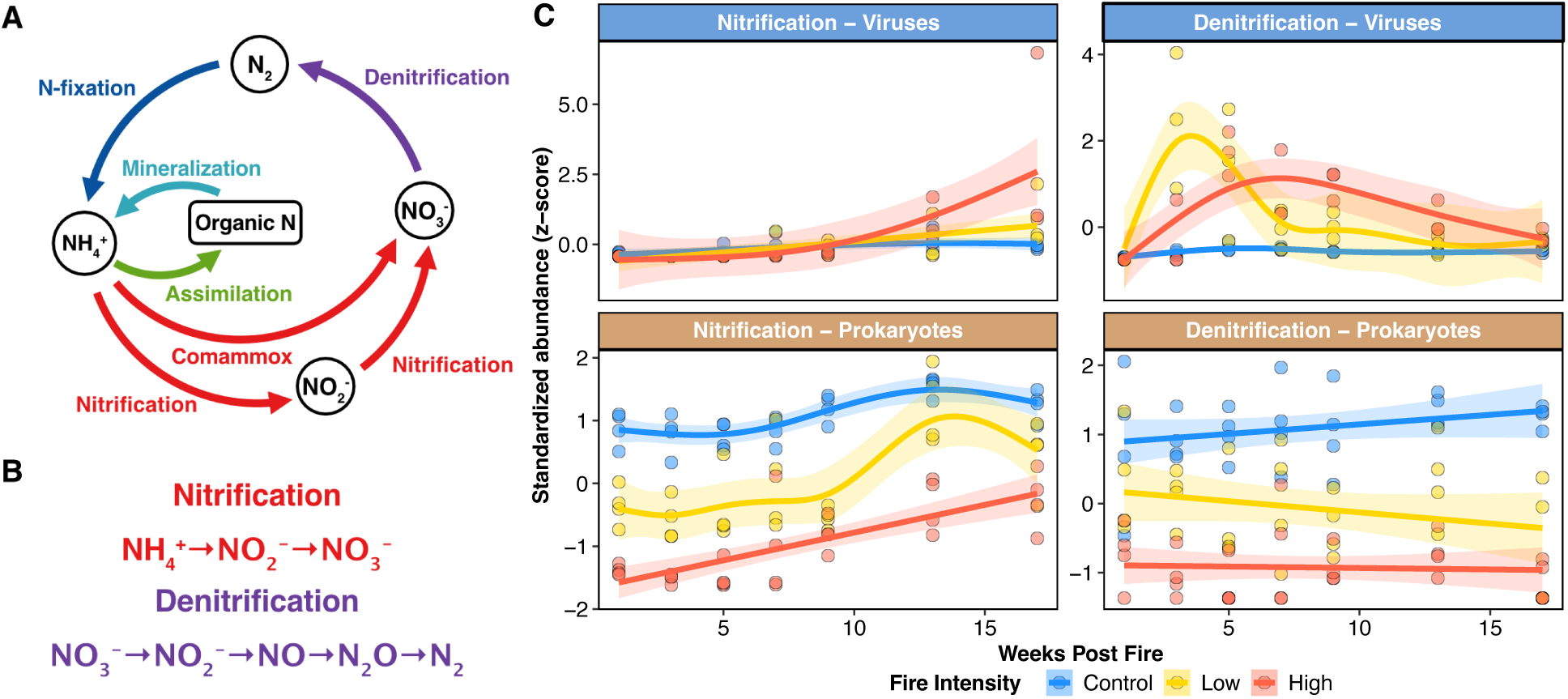
Viral predation within nitrogen-cycling guilds after fire. (A) Schematic of the soil nitrogen cycle highlighting the nitrification and denitrification pathways considered in this study. (B) Chemical equations for the nitrification and denitrification reactions considered in this study. (C) Temporal dynamics of summed standardized relative abundances (z-scored) of viruses and prokaryotes assigned to nitrification and denitrification guilds across fire intensity treatments. For prokaryotes, guilds were assigned using FAPROTAX (see Methods), and host-associated guilds were assigned to vOTUs based on the guilds of their predicted hosts. Lines represent Generalized Additive Model (GAM) smooths with 95% confidence intervals.

Predicted denitrifier viruses increased early in relative abundance, followed by a decline towards the end of the experiment. This pulse was more pronounced under low-intensity fire, whereas the high-intensity response proceeded more gradually. The relative abundance of the predicted denitrifier host guild remained below controls under both fire intensities (Figure 3C). The two guilds therefore showed contrasting viral trajectories, with the denitrifier pulse early in succession and the nitrifier increase only occurring in the final weeks.

### Fire-induced stochasticity and persistent divergence in RNA viral communities

Having established deterministic, host-coupled dynamics for most fire-responsive DNA viral groups examined, we next asked whether the RNA virome followed a comparable successional trajectory. Host prediction using RnaVirHost assigned fungi as the dominant, high-confidence hosts within the RNA virome (Supplementary Figure S8). Because mycoviruses are largely thought to lack an extracellular infectious stage (though this has not been extensively examined at the total community level in the soil environment) and nearly all have RNA genomes, the virus-host analyses applied to the DNA virome above do not translate well to mycoviruses, and methodological limitations (essentially, very few known and well-characterized soil mycoviruses) preclude robust RNA virus linkages to specific host taxa. We thus compared fire response trajectories for RNA viral communities overall, and we highlight patterns for specific RNA viral Taxa.

Across all replicates, pre-burn RNA viral communities were dominated by *Pisuviricota*, a phylum of predominantly positive-sense single-stranded RNA viruses, including many mycoviruses, whereas post-fire communities showed an increased relative abundance of *Duplornaviricota*, a phylum of double-stranded RNA viruses. In burned pyrocosms, this shift reflects differential loss rather than absolute increase, given that overall RNA viral richness fell by more than 90% at both intensities. Post-fire RNA viral communities also differed significantly from one another across replicates within the same treatment, while DNA viral communities did not (Figure 4). Specifically, within-treatment (replicate) beta-diversity (Bray-Curtis dissimilarity) was significantly greater in burned than in unburned RNA viral communities at both fire intensities (Control–Low: p = 0.0066; Control–High: p = 0.020), whereas within-treatment DNA viral community beta-diversity did not differ significantly between control and burned samples (all p > 0.22; Supplementary Figure S7A), suggesting greater stochasticity in post-fire RNA viromes. This heterogeneity persisted across the full 17-week experiment in RNA viromes, with burned treatments maintained higher within-treatment beta-diversity than controls at every timepoint, whereas DNA viral dispersion was indistinguishable among treatments throughout (Supplementary Figure S7B). Notably, within-treatment dissimilarity in high-intensity RNA viral communities showed no signs of convergence by week 17, suggesting that severe fire events can push RNA viral communities into persistently divergent successional trajectories, at least over the measured timescale of 17 weeks.

**Figure 4.**
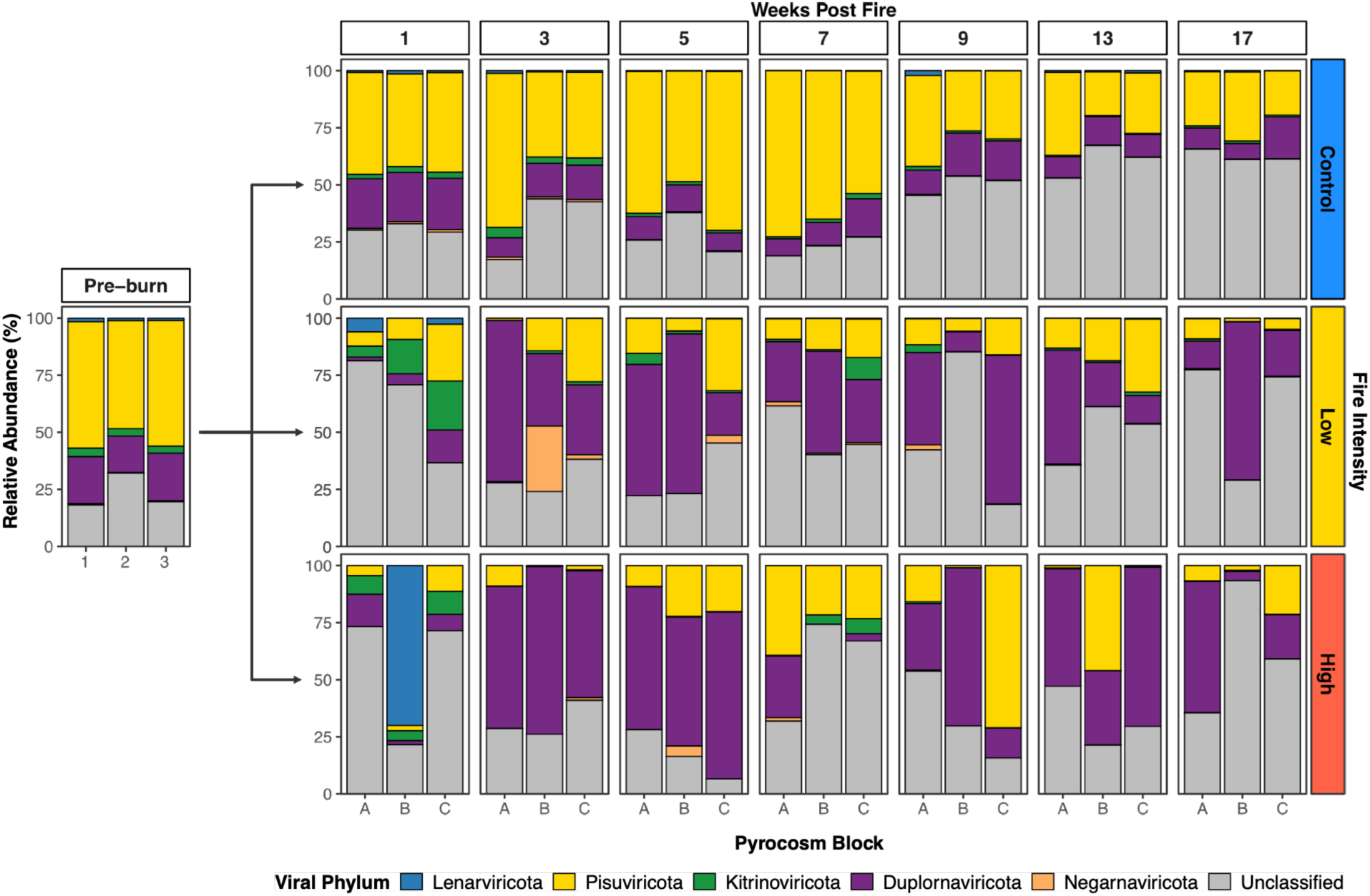
Temporal dynamics of RNA viral community composition across fire intensity treatments. Stacked bar charts showing the relative abundance of RNA viral phyla across pyrocosm blocks (A–C) and post-fire timepoints (1–17 weeks) for Control, Low-, and High-intensity treatments. The pre-burn community composition is shown in the left panel for reference, with arrows indicating the transition to post-fire communities (all pyrocosms were filled with the same pre-burn soil). Strip colors on the right indicate fire intensity treatment. Each stacked bar represents an individual pyrocosm replicate. Viral phylum assignments were made using MMseqs2 last common ancestor classification within RdRpCATCH. Of note for comparisons to other manuscripts from the same experiment: here, pyrocosm bucket replicates were relabelled from ACD to ABC for visual clarity, with buckets A labelled A, C labelled B and D labelled C.

To better understand the stochastic divergence of RNA viral communities after fire, we examined the ecological fates of pre-burn and post-fire RNA viral taxa alongside their DNA viral counterparts (Supplementary Figure S7C-D). While both RNA and DNA viromes lost similar proportions of their pre-burn communities following fire, scaled with intensity in both cases, the post-fire assembly process differed fundamentally between the two datasets (Supplementary Figure S7C). For DNA viruses, the post-fire community at both fire intensities was anchored by taxa that either appeared sporadically from timepoint to timepoint (but with consistent detection patterns among replicates) or established as part of the persistent virome across weeks 13-17 post-fire (Supplementary Figure S7D). In contrast, RNA viral communities under high-intensity fire were dominated by taxa present in pre-burn samples that failed to consistently persist, with highly limited stable recruitment of new RNA vOTUs by 13-17 weeks post-fire. This asymmetry reveals that the stochastic inter-replicate divergence among RNA viral communities was not driven by differences in fire-induced mortality relative to DNA viruses *per se*, but by a fundamental difference in the capacity for stable post-fire proliferation between DNA and RNA viromes.

To determine whether this divergence in post-fire assembly capacity was distributed evenly across the RNA virome or driven by specific taxonomic groups, we examined the ecological fate of each RNA viral phylum independently (Supplementary Figure S7E). Relative to unburned controls, fire intensity drove a shift toward higher proportions of failed persistence across all phyla, with sporadically and transiently detected taxa present throughout the experiment, confirming that stochastic assembly was an RNA virome-wide rather than taxon-specific phenomenon. However, the magnitude of fire sensitivity varied among RNA viral phyla.

*Lenarviricota* (predominantly single-stranded mycoviruses and RNA phages) retained almost no stably persisting RNA vOTUs at either burn intensity and showed the highest proportion of sporadically detected taxa, indicating high transience, regardless of fire intensity. In contrast, *Kitrinoviricota*, a phylum of positive-sense single-stranded RNA viruses, including many plant and invertebrate viruses, had the highest proportion of RNA vOTUs persisting across all post-fire timepoints after both low- and high-intensity fire (13% and 18% against 6% and 10% in *Pisuviricota*). This post-burn persistence suggests *Kitrinoviricota* harbors some genuinely fire-tolerant members. Together, these virus phylum-level patterns indicate that post-fire RNA viral communities were shaped by a broadly distributed failure of pre-burn taxa to persist, modulated by phylogenetic differences in fire sensitivity.

## Discussion

Fire imposes a short thermal pulse disturbance followed by a longer press disturbance from altered soil chemistry and microbial community structure^31^. Trait-based frameworks identify fire thermotolerance, fast growth, and ability to acquire post-fire resources as primary determinants of bacterial and fungal community assembly after wildfire^5,29,32,33^, but how viruses track their hosts under post-fire selection, and with what biogeochemical consequences, remains underexplored^8^. Our findings suggest that these same host traits and successional patterns provide a framework for interpreting viral succession, alongside viral lifestyle and modes of transmission (Figure 5).

**Figure 5.**
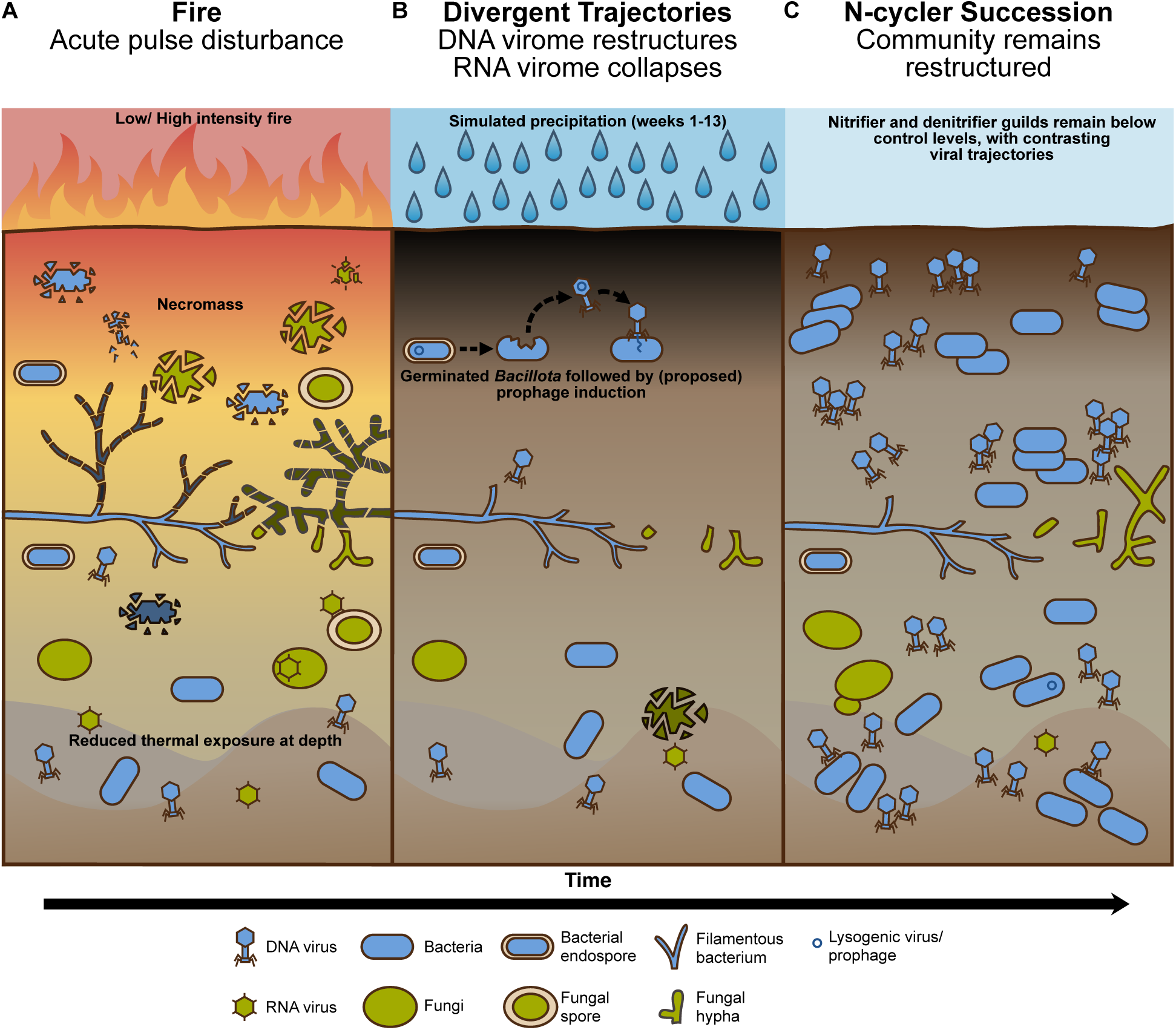
Conceptual model of post-fire viral assembly and functional recovery. (A) Acute Pulse Disturbance: fire intensity acts as a selective filter, creating a gradient of fire-driven mortality and survivor “refugia” (spores) while generating a pulse of ammonium (NH_4_^+^) from microbial necromass (“Pyromineralization”). (B) Divergent Trajectories: post-fire recovery follows two distinct modes. DNA viruses exhibit host-coupled recruitment, characterized by deterministic restructuring. In contrast, the RNA virome is governed by stochastic detection followed by local extinction. (C) N-cycling guild succession: viruses of nitrifier and denitrifier guilds follow contrasting trajectories within the restructured microbial communities. The RNA viral communities show limited evidence of recovery with sporadic detection of individual vOTUs in post-fire pyrocosms.

At the community scale, DNA virome richness declined the most of any measured community (including prokaryotes, fungi, and RNA viruses) yet recovered most rapidly. Across both DNA and RNA viromes, fire-induced declines exceeded those of host communities, extending evidence of higher viral sensitivity to pulse-press disturbances^34–36^. Modest losses of prokaryotic richness may have supported rapid DNA viral succession, even as changes in host community composition altered which viruses could proliferate. Persistence within host endospores and dispersal from deeper soils offer possible mechanisms for post-fire viral recovery, but pseudolysogeny, phage-plasmid states, and other forms of intracellular persistence may also support viral survival in low-resource environments^37,38^.

Further analyses of the DNA viral community revealed fire-enriched *Bacillota* phages were detected exclusively in burned treatments throughout the experiment. *Bacillota* are among the most consistently fire-enriched bacterial phyla across ecosystem types, a pattern attributed to their capacity for endospore formation and thermotolerance^4,39^. Predicted temperate phage lifestyles predominated in viromes (the viral particle fraction) at early post-fire timepoints, consistent with prophage induction, while fire intensity-dependent delays in peak *Bacillota* phage relative abundances are consistent with reduced spore survival under more severe thermal regimes^40,41^. This may reflect activation of a viral seedbank, with phage genomes persisting through the thermal pulse disturbance within dormant host spores^42^. Phage infection can trigger sporulation in *Bacillus* populations, entrapping phage genomes in developing spores, poised for reactivation on germination^43^. Our findings are consistent with this mechanism contributing to viral persistence and enrichment following fire. *Actinomycetota* phages presented a distinct successional trajectory, despite also appearing fire-enriched. Their predicted lifestyles were predominantly virulent, and phage enrichment occurred while host relative abundances remained below controls, indicating potential dispersal as virions from thermal refugia (such as deeper soils), rather than prophage induction^44^. Our data from deeper pyrocosm soils (5-10 cm) indicate that microbial communities persisted below the zone of lethal heating, consistent with the surface-limited heating from fire^6,41^. *Actinomycetota* are well-documented post-fire colonizers across burn severity gradients^5,8,29^, an enrichment attributed to stress-tolerant traits, including spore formation, thick cell walls, and desiccation resistance^8,45,27^. We propose that *Actinomycetota* recolonized the burned zone by hyphal extension from refugia and/or from germination of surviving spores, and that their phages bloomed as this growth proceeded, with virions spread to new hosts via the rewetted pore network^46–48^.

In addition to taxon-specific successional patterns, virus-host interactions extended to viruses of prokaryotic functional guilds mediating nitrogen cycling. Fire reduced both the guilds responsible for nitrification and denitrification, and the viruses predicted to infect them, consistent with previous findings of impaired post-fire N-cycling^8,49^. Virus-mediated lysis is an additional source of necromass beyond that produced by the fire itself ^50^, although this was not directly measured here. In burned pyrocosms, putative nitrifier viruses increased in weeks 13-17, and under high-intensity fire, this increase occurred while the nitrifier guild remained below control levels. This delay is consistent with the slow restoration of nitrification in other burned Mediterranean-climate soils, and underpinned by nitrification being restricted to chemolithotrophic specialists with limited taxonomic redundancy^45,51,52^. Denitrification, by contrast, is modular, distributed across many heterotrophic taxa and achieved at the community rather than organismal level^53,54^. Denitrifier viruses instead increased early before declining, with the pulse (high relative abundance increase, short duration) more pronounced under low-intensity fire. This mirrors the intensity dependence of denitrification, where low-intensity burns stimulated denitrification while high-intensity burns constrain it through loss of microbial biomass, labile carbon, and nitrate^55,49^. Within both nitrifier and denitrifier guilds, viral relative abundances presumably tracked host activity. Viral dynamics may therefore be more attuned to host metabolic activity than abundance, though testing this would require metatranscriptomics or activity-based measurements.

The RNA virome, dominated here by putative mycoviruses, largely failed to recover after fire. Unlike bacteriophages, mycoviruses are thought to lack an extracellular infectious stage, propagating through vertical inheritance or hyphal fusion^21,22^, so extracellular RNA viral particles here may represent passive cellular leakage rather than a replication-competent pool. However, free RNA soil viruses are little-studied and may include infective pools with unknown ecological consequences^18,56^. Both fungal and RNA viral richness were strongly suppressed by fire, and we therefore infer that fungal mortality severed most routes of viral transmission, consistent with soil RNA viral abundances tracking the size and activity of their predominantly eukaryotic host communities^57,58^. Which fungal individuals survived in each pyrocosm therefore determined which viruses could persist^28^, and priority effects likely influenced this divergence, resulting in stochastic RNA viral community assembly patterns as the fungal community slowly re-established. Mycoviral resilience after disturbance here was therefore largely shaped by the host-virus system, rather than intrinsic properties of the viruses themselves.

Together, these findings extend trait-based frameworks from plants, bacteria, and fungi into the viral domain. Viral phenotypes such as replication strategy, host range, and transmission mode have rarely been treated as predictive traits^59,60^. Just as functional traits predict plant and post-fire microbial community responses^29,32,61,62^, our results suggest that viral fate after disturbance may be predictable from the intersection of host life-history and viral lifestyle. This is consistent with evidence that host biogeography is the primary determinant of viral distribution^63^, and that viral communities are structured rather than random^64^. The response trajectories identified here (emerging from a dormant seedbank, dispersed from thermal refugia, depleted due to host resource limitation, and severed from hosts by mortality) are unlikely to be fire-specific and may generalize to other pulse-press disturbances that differentially disrupt host survival and viral transmission routes. Viral communities are not passive casualties of disturbance but structured participants in post-fire succession, and although the fate of individual populations may be stochastic, the response categories are predictable enough to inform models of post-disturbance dynamics.

## Materials and methods

### Site location and soil collection

Soil was collected from a fire-adapted chaparral shrubland within the Cleveland National Forest, Southern California, USA (Supplementary Figure S1 and Supplementary Table S1). This site was selected because its bacterial and fungal communities had already been characterized across nine timepoints during the first post-fire year, providing an established baseline for the host communities of interest^5^. Soil for the pyrocosms was collected from the unburned control plots of that study. At the time of sampling, the site had not experienced a recorded fire in the past 70 years, with the most recent historical burn being the 1954 Jameson fire^65^. Three collections were made on May 15^th^, June 5^th^ and August 17^th^ 2023, from randomized locations within approximately 20 m of a ridge-top trail. Soil was collected from the top 20 cm and large plant material and surface rocks were excluded during collection. Dried leaves and twigs from local vegetation were collected for kindling. After transport to UC Riverside, bulk soil was air-dried and sequentially sieved to 1 cm and 2 mm to further remove small rocks, stones, and plant material. Soil across all three collections was homogenized to produce a single composite source and subsampled for pre-burn total DNA and virome DNA/RNA extractions.

### Pyrocosm construction, simulated wildfire and study design

A total of 24 pyrocosms were constructed (3 intensities × 8 replicates) as described by Bruns et al.^25^, and further details are included in the supplementary methods. Homogenized soil was packed into 9 L galvanized steel buckets to a depth of 15 cm, with K-type thermocouples placed at 5 cm and 10 cm. Pyrocosms were burned on September 5^th^ 2023 at three intensities (Control – no burn; Low Intensity – 100 g crushed charcoal, 10 g kindling; High Intensity – 320 g crushed charcoal, 10 g kindling), and temperatures recorded with a datalogger for 24 hours post-ignition. Fires were ignited using cardboard and kindling taken from the soil collection area. Maximum surface temperatures were estimated by fitting an equation to the maximum temperatures at 5 cm and 10 cm using R v4.5.0 (see data and code availability and Supplementary Methods).

To ensure sufficient quantities of soil for both microbiological and biogeochemical analyses, while accounting for the finite soil volume of each pyrocosm, pyrocosms were grouped into pairs within each intensity treatment based on their maximum soil temperatures at 5 cm and 10 cm depths, minimizing the Euclidean distance between paired pyrocosms. Paired pyrocosms from each fire intensity were designated for microbiology (A-D) and biogeochemistry assays (E-H) and arranged in four randomized blocks (A:E, B:F, C:G and D:H). Following burning, pyrocosms were covered with aluminum foil to minimize contamination, transferred to the laboratory at UC Riverside, and stored at ambient room temperature for 7 days before the first sampling timepoint.

To simulate post-fire precipitation, water was applied as ice 24 hours before each sampling event (except at the final timepoint, by which time soil moisture was already elevated). The mass of water added was calculated to replicate average rainfall in the equivalent time period post-wildfire (for precise quantities, see Supplementary Table S2). Soil samples were collected using 60 mL sterile syringes with the plunger and tip removed and separated into 0-5 cm and 5-10 cm depth. For DNA/RNA extractions, a single core was taken from the same pyrocosm within each fire-intensity pair per block at each time point and then subsampled by depth. Approximately 25 g of soil per sample and depth was shipped on wet ice overnight to UC Davis for virome DNA/RNA extraction, and samples were stored at 4 °C before processing within 4 days of collection. Soil for total DNA extraction was frozen and stored at −80 °C immediately after sampling. For biogeochemical assays, which require larger sample volumes, a separate core from the microbiology pyrocosm was homogenized with one from its paired biogeochemistry pyrocosm to produce a single 0-10 cm subsample. This study and sampling design yielded 172 soil samples (172 = 4 preburn + 3 treatments × 2 depths × 7 timepoints × 4 replicates) each for total and virome nucleic acid extractions, and 88 soil samples for biogeochemistry analyses, including all pre-and post-burn samples.

### Total DNA extraction and 16S/ITS rRNA gene amplicon sequencing

Total DNA was extracted from 0.25 g of soil using the PowerSoil Pro DNA extraction kit (Qiagen) according to the manufacturer’s instructions, with the modification of adding 100 µL buffer ATL to 700 µL of buffer C1 and incubating samples in the combined lysis buffer overnight at 4 °C to enhance DNA yields. Prokaryotic 16S V4 and fungal ITS2 rRNA gene regions were amplified using 515F/806R^66^ and ITS4-fun/5.8S-Fun^67^ primers respectively as previously described^5,24^, with full PCR protocols provided in the Supplementary Methods^28^. Amplicons were purified, pooled, and sequenced with an Illumina MiSeq V3 2 × 300 bp kit at the University of California Riverside Institute for Integrative Genome Biology. Paired-end demultiplexed reads were processed using QIIME2^68^ with CutAdapt^69^ used for adaptor removal by the sequencing center, and DADA2 v2020.8^70^ for chimera removal and ASV generation. Fungal ASVs were classified against the UNITE database v8.2^71^, with non-fungal reads removed, while prokaryotic ASVs were classified against SILVA v132^72^, with mitochondrial and chloroplast reads excluded prior to analysis. Putative contaminants were identified and removed using R v4.5.0 and decontam v1.28.0^73^ (prevalence threshold = 0.5) based on negative controls including extraction blanks, library controls, and mock communities.

### Virus-like particle enrichment and viral DNA and RNA extraction and sequencing

VLPs were purified from 10 g of soil by three sequential rounds of resuspension in protein-supplemented PBS, orbital shaking, and low-speed centrifugation, followed by two rounds of higher-speed centrifugation, sequential filtration through 5 µm and 0.2 µm PES membranes, and ultracentrifugation to pellet VLPs, as previously described^18,35^ with modifications detailed in Supplementary Methods. VLP concentrates were treated with RNase A and DNase to remove free nucleic acids prior to DNA/RNA co-extraction using the AllPrep PowerFecal Pro kit (Qiagen). For pre-burn and week 1 samples only, parallel processing without nuclease treatment was performed to maximise vOTU recovery; non-nuclease-treated samples were used solely for viral contig discovery and excluded from all relative abundance analyses. Sequencing libraries were prepared by the DNA Technologies & Expression Analysis Core, UC Davis, using the KAPA DNA HyperPrep Kit (DNA) and KAPA Stranded RNA-Seq Kit (RNA) following DMSO treatment^74^ and ribodepletion, with 150 bp paired-end sequencing to a target depth of 10 Gbp per library on the Illumina NovaSeq X platform.

### Virome sequencing read quality control and assembly

Quality trimming, adapter removal, error correction and deduplication were performed using BBDuk, Tadpole, and Clumpify respectively (BBTools suite v39.1^75^; settings provided in Supplementary Table S4). DNA virome libraries, which were sequenced across three runs, underwent per-run error correction and deduplication prior to read concatenation. Raw and trimmed read quality was assessed using FastQC v0.12.1^76^ and MultiQC v1.14^77^. Quality-controlled reads were assembled into contigs using MEGAHIT v1.2.9^78^ (--k-min 27, --presets meta-large), with RNA virome reads from all samples combined prior to co-assembly to maximise RNA viral contig recovery.

### Viral contig identification, extension and filtering

Viral contigs were identified from DNA assemblies using geNomad v1.7.0 (database v1.3, end-to-end --cleanup --composition virome --enable-score-calibration -t)^79^. RNA viral contigs were identified by searching 6-frame protein translations of all contigs in the RNA co-assembly within a 400-300,000 bp size range for RNA-dependent RNA polymerase (RdRp) signatures using the tool RdRpCATCH v0.0.7 (--gen_code 1)^80^ and RdRp pHMM profiles from eight large-scale RNA virus discovery meta-analyses^81–88^.

Deduplicated reads used in assembly were mapped back to all assembled contigs using minimap2 v2.29 and SAMtools v1.22 (-axsr | samtools view -u | samtools sort)^89,90^ to generate sorted BAM files, with per-contig coverage calculated using CoverM v0.7.0 (contig --methods metabat --output-format dense)^91^. Viral contigs were extended using COBRA v1.2.3 (-a megahit -mink 27 -maxk 127)^92^ separately on DNA assemblies and the RNA co-assembly. For proviral sequences, the full parent contig was used as the query rather than the trimmed provirus, preserving assembly graph context required for extension. geNomad was rerun on all DNA contigs after extension to confirm viral identity, re-call genes and prophage boundaries. COBRA was similarly used to extend all RdRp-containing RNA contigs with RdRpCATCH rerun on all RNA contigs post-extension to re-confirm RdRp signatures.

The collection of RNA viral contigs was further supplemented with Riboviria genomes from IMG/VR v4^93^ by mapping RNA virome reads to all Riboviria genomes in the database using minimap2 (-axsr -K 1G --sam-hit-only -2 -N 0 | samtools view -u | samtools sort), and coverage calculated using CoverM (--min-read-percent-identity 90 --min-covered-fraction 0.75 --methods covered_fraction) retaining those with ≥75% breadth at 1x depth and ≥90% read average nucleotide identity (ANI). RdRpCATCH was then used to identify RdRp signatures in the IMG/VR genomes identified as present as described above. To exclude false positives arising from cellular reverse transcriptases, all 6-frame translations produced by RdRpCATCH of the identified RNA viral genomes were searched against a combined HMM library of Pfam RVT_1 (PF00078.32) and RVT_2 (PF07727.20) using HMMER^94^ (hmmsearch; E ≤ 1×10⁻⁵), and contigs with significant hits removed.

RNA viral taxonomy was assigned using a hierarchical priority scheme. For RNA vOTUs whose representative sequence originated from IMG/VR, the IMG/VR taxonomy was used directly. For remaining RNA vOTUs, taxonomy assignments from RdRpCATCH were used. Where this returned no classification, RNAVirHost v1.0.5^95^ (rnavirhost classify_order, default settings) was used to assign order-level taxonomy, which was subsequently mapped to phylum-level assignments using the ICTV 2024 taxonomy release^96^.

### Viral operational taxonomic unit clustering

DNA viral contigs were filtered by length to ≥10 kbp^97^ or to between 1-10 kbp and a phylum assignment of *Monodnaviria* from geNomad, and clustered into viral operational taxonomic units (vOTUs) at ≥95% ANI over 85% alignment fraction (AF) of shortest contig using MegaBLAST v2.14.0 and custom Python scripts implementing the Leiden clustering algorithm derived from CheckV^93,98,99^ (see code availability statement). RNA viral contigs were clustered into species-level operational taxonomic units (referred to as RNA vOTUs, to distinguish them from DNA viral vOTUs) by clustering RdRp amino acid sequences from contigs assembled in this study together with those from Riboviria sequences present in these samples using MMseqs2 v17.b804f (ClusterMMSeqs.py --wgAAI 90 --all) at ≥90% average amino acid identity (AAI).

This protein-based threshold was used in place of nucleotide ANI to reflect the substantially higher mutation rates of RNA viruses, for which nucleotide-level species boundaries are not appropriate^100^.

### Viral read mapping and relative abundance calculation

To calculate relative abundance, DNA reads were mapped to vOTU representative sequences using minimap2 (-axsr), and relative abundances calculated in transcripts per million (TPM) using CoverM (contig -t --methods tpm --min-read-percent-identity 90 --min-covered-fraction 0.75), requiring ≥75% breadth at 1× depth and ≥90% read ANI. For RNA vOTUs, reads were mapped using the same parameters to RNA viral genomes dereplicated to ≥95% ANI and ≥85% alignment fraction (AF) rather than to single RNA vOTU representative sequences. This approach balances two competing sources of error: mapping to insufficiently dereplicated targets risks distributing reads ambiguously across near-identical sequences and inflating TPM estimates, while mapping solely to representative sequences risks false negatives where reads from divergent RNA vOTU members fail to map entirely. Relative abundance was therefore calculated as the sum of TPM values across all dereplicated genomes assigned to each RNA vOTU cluster. Non-nuclease-treated pre-burn and week-1 samples were excluded from relative abundance analyses as described above.

### Host prediction, lifestyle and functional assignment

DNA viral host prediction was performed using iPHoP v1.0 (default settings, database Aug_2023_pub_rw)^101^, an integrated machine learning framework that combines multiple alignment-based and alignment-free host prediction approaches, including BLAST, CRISPR spacer matching, and k-mer similarity methods, with a phage-based classifier (RaFAH) to generate a composite confidence score for each predicted virus-host genus pair at an estimated genus-level false discovery rate of <10%. As a small fraction of host-predicted vOTUs were assigned archaeal hosts, we refer to the host-predicted set collectively as prokaryotic viruses, and use “phage” where claims concern specific bacterial phyla. RNA viral host prediction was performed using RNAVirHost v1.0.5^95^ (rnavirhost predict, default settings).

DNA viral lifestyle was predicted using BACPHLIP v0.9.6 (--multi_fasta)^102^ which uses a random forest classifier based on presence/absence of lysogeny-associated protein domains. Results were later filtered in R v4.5.0 using a more stringent score threshold of ≥0.8 to minimize false positive virulent classifications.

### Alpha diversity and log response ratio analysis

All analyses in this and subsequent sections were performed with R v4.5.0. Data were visualized with ggplot (part of the tidyverse v2.0.0 suite)^103^. Major packages are cited, and code is available from the manuscript’s GitHub repository (see code availability statement). Observed species richness was calculated for each sample across all four community types as the count of taxa with non-zero relative abundance. Log response ratios (lnRR) were used to quantify the effect of fire on richness while isolating fire-driven change from background temporal dynamics in unburned soils. Samples returning infinite or undefined lnRR values were excluded prior to modeling.

To model temporal recovery dynamics and estimate the effects of fire intensity and soil depth on richness suppression, a generalized additive model (GAM) was fitted per community type using the mgcv package (v1.9.4)^104^, with restricted maximum likelihood (REML) smoothness estimation. GAMs were selected over parametric models to accommodate non-linear temporal recovery dynamics without imposing a predetermined functional form. Fire intensity and soil depth were included as fixed effects, with Control and 0–5 cm as reference levels respectively. Intensity-specific thin-plate regression spline smoothers on weeks post-fire (k=4) were included to allow recovery trajectories to differ between Low- and High-intensity treatments. RNA viral communities were sequenced from 0-5 cm depth only due to budgetary constraints and depth was therefore omitted from the RNA viral GAM. Model predictions and approximate 95% confidence intervals (±2 × standard error of predicted fit) were generated within the observed week range for each intensity group to avoid extrapolation. Statistical significance of fixed effects (fire intensity and soil depth) was assessed via Wald-type t-tests as implemented in the mgcv GAM summary, with p-values reported for each term.

### Beta diversity, community composition and turnover

Bray-Curtis dissimilarity matrices were calculated from Hellinger-transformed relative abundance tables after removal of singleton taxa, using the vegan package (v2.7.2)^105^. Non-metric multidimensional scaling (NMDS) ordinations were computed using vegan::metaMDS. The effects of fire intensity, sampling time, and soil depth on community composition were assessed using partial PERMANOVA (vegan::adonis2, by = “margin”, 999 permutations), with pyrocosm replicate used as a stratification variable to account for the experimental design.

Pairwise correlations between community dissimilarity matrices were assessed using Mantel tests with Pearson’s correlation (vegan::mantel, 999 permutations). For comparisons involving RNA viral communities, non-RNA datasets were subset to surface samples prior to the Mantel test to ensure comparability.

To characterize compositional divergence from pre-fire baseline, Bray-Curtis dissimilarity between each post-fire sample and all pre-burn samples was extracted from the dissimilarity matrices, and temporal trends were visualized using GAMs as described for lnRR (mgcv, k=4, REML). Community turnover rate was quantified as the Bray-Curtis dissimilarity between the same replicate at consecutive timepoints divided by the elapsed time interval (weeks), with values plotted at interval midpoints.

Within-group beta dispersion (distance-to-centroid) was calculated using vegan::betadisper (type = “median”, bias.adjust = FALSE) across all treatment groups, restricted to 0–5 cm surface samples. To test whether dispersion differed significantly between fire intensity treatments, linear mixed models were fitted per dataset using lme4 v1.1.38^106^ (Centroid_Dist ∼ Intensity + Replicate + (1| Intensity:Replicate), REML = TRUE), where Replicate identifies the pyrocosm block and its interaction with intensity identifies the repeatedly sampled individual pyrocosms. Pairwise contrasts were assessed via Tukey-adjusted estimated marginal means (emmeans package v2.0.1^107^).

### Differential prevalence analysis of DNA vOTUs

Differential prevalence analysis of DNA vOTUs was performed using MaAsLin3 (v3.0.12)^108^. Prior to analysis, singleton vOTUs (those present in only one sample) were removed and relative abundances renormalized to reflect the composition of the detectable community. The model formula included fire intensity, soil depth, and weeks post-fire as fixed effects, with pyrocosm block as a random effect (∼Intensity + Depth + WeeksPostFire + (1|Block)). vOTUs present in fewer than 5% of samples were excluded prior to model fitting. As the majority of vOTUs were detected in four or fewer weeks, prevalence coefficients for the Intensity term were used as the primary measure of fire response. A Benjamini-Hochberg correction was applied to raw prevalence p-values for this term across all vOTUs. vOTUs were classified as fire-enriched or fire-suppressed where a significant positive or negative prevalence coefficient was identified in one or both fire intensity treatments (FDR-adjusted p < 0.05). vOTUs exhibiting opposing significant coefficients between Low- and High-intensity treatments were excluded from classification.

### Ecological fate classification

Ecological fate classification was performed for DNA vOTUs and RNA vOTUs independently, restricted to 0–5 cm surface samples. Taxa were first partitioned by their relationship to the pre-burn community: those detected (relative abundance > 0 after coverage filtering) in pre-burn samples were designated legacy taxa, while those detected exclusively post-fire were designated recruits. For each intensity treatment, the proportion of pre-burn legacy taxa detected at any point across all post-fire timepoints was calculated as a measure of fire-induced extirpation independent of post-fire trajectory.

Legacy taxa were further classified by their post-fire persistence: taxa detected at all post-fire sampling timepoints were classified as “Persisted post-fire”; those absent from at least one post-fire timepoint but present at both weeks 13 and 17 (i.e. the two timepoints covering the final four weeks of the experiment) were classified as “Recovered post-fire”; and those failing to meet either criterion were classified as “Failed to persist”. Recruit taxa were classified as “Established post-fire” if detected at both weeks 13 and 17; “Transiently detected” if absent from both late timepoints but present across a consecutive span of two or more sampling timepoints; and “Sporadically detected” otherwise.

### Nitrogen-cycle host-metabolism assignment

Nitrogen-cycling functional guilds were assigned to both prokaryotic ASVs and DNA vOTUs using FAPROTAX v1.2.11^30^, a literature-curated database linking taxa to experimentally validated metabolic phenotypes. As FAPROTAX requires NCBI-formatted taxonomy, prokaryotic ASV and vOTU predicted host taxonomy were first converted separately to NCBI nomenclature via a genus-level lookup table mapping GTDB to NCBI names, derived from the GTDB r214 taxonomy snapshot and augmented with NCBI Taxonomy queries for unresolved taxa (taxizedb). Converted taxonomy strings were passed to FAPROTAX (default settings), and the resulting functional group assignments were consolidated into nitrification and denitrification guilds. Guild-level relative abundances were calculated as the summed relative abundance across all ASVs or vOTUs assigned to each guild within each sample, then z-score normalized across all timepoints and treatments, including pre-burn samples, and modelled using GAMs (mgcv, REML; basis dimension k=6).

## Acknowledgements

We thank Dylan Enright, Arik Joukhajian, M. Fabiola Pulido Barriga, Esbeiry Cordova-Ortiz, and J. Kemner for assistance in collecting chaparral soil, and the Cleveland National Forest, US Forest Service, for permitting sample collection. We thank Peggy Mauk for assistance at the UCR AgOps facility and Ryan Quaal for assistance with pyrocosm burn. We thank Marcos Caiafa for assistance in troubleshooting pyrocosms, and Lucie Jiraska for assistance in processing virome DNA and RNA extractions.

Virome DNA and RNA sequencing was carried out by the DNA Technologies and Expression Analysis Core at the UC Davis Genome Center, supported by NIH Shared Instrumentation Grant 1S10OD010786-01. Computational resources were provided by the High Performance Computing Core Facility at the University of California, Davis.

This work was supported by the U.S. Department of Energy (DOE), Office of Science, Office of Biological and Environmental Research (BER), Genomic Science Program, award number DE-SC0023127 (JBE, SDA, MJW, PMH and SIG (grant PI)).

## Author contributions

Luke S. Hillary: Conceptualization; Methodology; Formal analysis; Investigation (virome sample processing, virus-like particle enrichment, viral nucleic acid extraction, and virome sequencing library preparation); Data curation; Visualization; Writing – original draft; Writing – review & editing

Maria E. Ordoñez: Conceptualization; Investigation (total DNA extraction, amplicon PCR, pyrocosm construction and burn); Writing – review & editing

Basubi Binti Zhilik: Conceptualization; Investigation (pyrocosm construction and burn, amplicon sequencing data processing); Writing – review & editing

Kenneth M. Czapla: Conceptualization; Investigation (pyrocosm construction and burn); Writing – review & editing

Steven D. Allison: Conceptualization; Funding acquisition; Writing – review & editing

Michael J. Wilkins: Conceptualization; Funding acquisition; Writing – review & editing

Peter M. Homyak: Conceptualization; Supervision (K.M.C.); Project administration; Funding acquisition; Writing – review & editing

Sydney I. Glassman: Conceptualization; Investigation (pyrocosm burn); Supervision (B.B.Z. and M.E.O.); Project administration; Funding acquisition; Writing – review & editing

Joanne B. Emerson: Conceptualization; Investigation; Supervision (L.S.H.); Project administration; Funding acquisition; Writing – review & editing

## Data and code availability

Raw sequencing data are being deposited in the NCBI Sequence Read Archive (SRA) and accession numbers will be added before journal submission. Filtered viral contigs will be deposited in GenBank. Code used in the processing and analysis of the raw data described here will be made publicly available on publication at https://github.com/LSHillary/ChaparralPyrocosmManuscript.

## Supplementary tables

**Supplementary Table S1.** Physical and environmental characteristics of the chaparral sampling site. Soil properties are derived from the Friant Series Official Soil Series Description^109^ unless otherwise stated. Fire history derived from Cal Fire FRAP historical fire perimeter database^65^.

| **Property** | **Value** |
|---|---|
| Location | Cleveland National Forest, Southern California, USA |
| Latitude | 33°40'5.33"N |
| Longitude | 117°27'21.72"W |
| Elevation | ~1260 m |
| Biome | Mediterranean shrubland biome [ENVO:01000229]<sup>110</sup> |
| Vegetation cover | Chaparral<sup>109</sup> - mixed chamise (*Adenostoma fasciculatum*) and manzanita (*Arctostaphylos* spp.) |
| Climate | Mediterranean - hot, dry summers and cool, wet winters |
| Soil series | Friant fine sandy loam<sup>109</sup> |
| Soil classification | Mollisol; Loamy, mixed, thermic Lithic Haploxerolls<sup>109</sup> |
| Parent material | Mica schist, quartz schist, and gneiss<sup>109</sup> |
| Drainage class | Well drained<sup>109</sup> |
| pH | 6.4-6.6<sup>109</sup> |
| Sampling depth | < 20 cm |
| Gravimetric water content | 4.2% |
| Fire history | Last recorded fire at time of sampling – 1954 Jameson fire. The sampling site burned again in the 2024 Airport fire<sup>65</sup>. |

**Supplementary Table S2.** Mass of ice (g) added to pyrocosms at each timepoint to simulate post-fire precipitation. Ice mass from T2-T5 based on the reduced undisturbed surface area of the pyrocosms. Ice mass reduced in T6 and ceased at T7 to prevent waterlogging.

|  |  | **Microbiome Pyrocosms A-D** | **Biogeochemistry Pyrocosms E-H** |
| **Timepoint** | **Weeks post-fire** | **Ice mass (g)** | **Ice mass (g)** |
|---|---|---|---|
| T1 | 1 | 511 | 511 |
| T2 | 3 | 498 | 505 |
| T3 | 5 | 485 | 498 |
| T4 | 7 | 478 | 459 |
| T5 | 9 | 471 | 452 |
| T6 | 13 | 200 | 200 |
| T7 | 17 | 0 | 0 |

**Supplementary Table S3.** Quality control and trimming parameters for DNA and RNA virome sequencing reads

| **Stage** | **Program** | **Command** |
|---|---|---|
| Quality control and trimming (DNA) | BBDuk v39.1 | ref=adapters,phix ktrim=r k=23 mink=10 rcomp=t hdist=1 tpe tbo qtrim=r trimq=10 maxns=3 maq=3 minlen=50 mlf=0.333 mingc=0.05 maxgc=0.95 |
| Quality control and trimming (RNA) | BBDuk v39.1 | ref=adapters,phix ktrim=r k=23 mink=10 hdist=1 rcomp=t tbo tpe qtrim=r trimq=10 maxns=3 maq=20 minlength=50 mingc=0.05 maxgc=0.95 trimpolyg=10 ftr=149 |
| Error correction (DNA and RNA) | Tadpole v39.1 | mode=correct ecc=t prefilter=1 |
| PCR duplicate removal (DNA and RNA) | Clumpify v39.1 | dedupe subs=0 passes=2 |

**Supplementary Table S4.** Modelled changes in log response ratios between datasets. The initial impact is calculated as the mean Log-Response Ratio (lnRR) ± standard deviation at 1 week post-fire, where n represents the number of successful sequence replicates. Temporal successional dynamics were modeled using generalized additive (). The Estimated Degrees of Freedom (EDF) represents the complexity of the successional trajectory (where EDF = 1 indicates a linear response). Statistical significance (P value) denotes whether the community richness changed significantly over the 17-week study period.

| **Dataset** | **Term** | **Estimate** | **Std error** | **P value** |
|---|---|---|---|---|
| **DNA viruses** | Intercept (Low Intensity, 0-5cm) | -0.829 | 0.148 | < 0.001 |
| **DNA viruses** | Fire Severity (High vs Low) | -1.07 | 0.170 | < 0.001 |
| **DNA viruses** | Depth (5-10 vs 0-5cm) | 0.511 | 0.170 | 0.004 |
| **Prokaryotes** | Intercept (Low Intensity, 0-5cm) | -0.582 | 0.079 | < 0.001 |
| **Prokaryotes** | Fire Severity (High vs Low) | -0.399 | 0.094 | < 0.001 |
| **Prokaryotes** | Depth (5-10 vs 0-5cm) | 0.574 | 0.095 | < 0.001 |
| **RNA viruses** | Intercept (Low Intensity, 0-5cm) | -1.98 | 0.163 | < 0.001 |
| **RNA viruses** | Fire Severity (High vs Low) | -1.37 | 0.231 | < 0.001 |
| **Fungi** | Intercept (Low Intensity, 0-5cm) | -1.48 | 0.122 | < 0.001 |
| **Fungi** | Fire Severity (High vs Low) | -1.10 | 0.140 | < 0.001 |
| **Fungi** | Depth (5-10 vs 0-5cm) | 0.821 | 0.141 | < 0.001 |

**Supplementary Table S5.** GAM smooth term parameters describing post-fire richness suppression across community types. The initial impact of fire is calculated as the mean log-response ratio (lnRR = ln[Burned/Control]) ± standard deviation at one week post-fire, where n represents the number of successful sequence replicates. Temporal successional dynamics were modelled using generalized additive models (GAMs, mgcv v1.9.4). The Estimated Degrees of Freedom (EDF) represents the complexity of the successional trajectory, where EDF = 1 indicates a linear response and higher values indicate increasingly non-linear dynamics. Statistical significance (p value) denotes whether community richness changed significantly over the 17-week study period within each intensity-depth combination. RNA viromes were sequenced from 0–5 cm surface samples only. Depth was omitted from the RNA virus model; the High-intensity Prokaryotes 0–5 cm combination is omitted as the smooth term was shared across depths within each intensity group.

| **Dataset** | **Intensity** | **Depth** | **1 week mean lnRR ± SD** | **n (1 week)** | **EDF** | **p value (smooth)** |
|---|---|---|---|---|---|---|
| **DNA Viruses** | High | 5-10 cm | -6.43 ± 0.25 | 3 | 2.93 | < 0.001 |
| **DNA Viruses** | High | 0-5 cm | -6.08 ± 0.21 | 3 | 2.93 | < 0.001 |
| **DNA Viruses** | Low | 5-10 cm | -2.77 ± 1.00 | 3 | 2.88 | < 0.001 |
| **DNA Viruses** | Low | 0-5 cm | -4.59 ± 1.29 | 3 | 2.88 | < 0.001 |
| **Prokaryotes** | High | 5-10 cm | 0.02 ± 0.24 | 4 | 2.19 | 0.333 |
| **Prokaryotes** | Low | 5-10 cm | -0.02 ± 0.11 | 4 | 2.66 | < 0.001 |
| **Prokaryotes** | Low | 0-5 cm | 0.32 ± 0.20 | 4 | 2.66 | < 0.001 |
| **RNA Viruses** | High | 0-5 cm | -3.43 ± 0.06 | 3 | 1 | 0.242 |
| **RNA Viruses** | Low | 0-5 cm | -2.63 ± 1.08 | 3 | 1.35 | 0.005 |
| **Fungi** | High | 5-10 cm | -0.25 ± 0.19 | 2 | 1.84 | 0.049 |
| **Fungi** | Low | 5-10 cm | -0.12 ± 0.21 | 4 | 2.79 | 0.025 |
| **Fungi** | Low | 0-5 cm | -0.06 (n=1) | 1 | 2.79 | 0.025 |

## Supplementary Methods

### Pyrocosm construction, simulated wildfire burn and storage

Combustion material was formed from 100g (Low Intensity) or 320g (High Intensity) crushed accelerant-free charcoal (B&B oak briquettes) and 10 g (Low Intensity) or 10g (High Intensity) of dried manzanita/chamise leaves and twigs taken from the soil collection site for kindling.

Charcoal and kindling were positioned in 15x55cm cardboard rings with bamboo skewers to suspend the fuel 5cm above the surface. Fires were ignited using a crumpled sheet of newspaper, and monitored during the burn.

The mean maximum surface temperature was extrapolated using the equation:

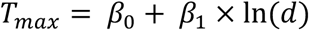

Where:

• *T_max_* = peak observed temperature (°C)

• *d* = depth below the soil surface (cm)

• *β*_1_= the slope coefficient, representing the thermal decay rate of the pyrocosm soil

• *β*_0_ = the y-intercept, representing the theoretical temperature at a depth of 1 cm where ln(1) = 0

We used the extrapolated temperature at a depth of 1 cm as a proxy for surface temperature as ln(0) is undefined and using 0.1 cm to represent the surface would be highly sensitive to minor variations in changes in the slope (*β*_1_).

### Amplicon PCR parameters

Prokaryotic 16S V4 and fungal ITS2 regions were amplified using a two-step PCR strategy^28^. For PCR1, undiluted DNA (fungi, 5 µl) or 1:10 diluted DNA (bacteria, 1 µl) was combined with gene-specific primers (0.5 µl each, 10 µM) and AccuStart II PCR Tough Mix (Quantabio) in a 25 µl reaction. Thermocycler conditions were 94 °C for 2 min, followed by 30 (bacteria) or 31 (fungi) cycles of 94 °C for 30 s, 55 °C for 30 s, and 68 °C for 2 min, with a final extension at 68 °C for 10 min. PCR products were verified by gel electrophoresis and cleaned with AMPure XP magnetic beads (Beckman Coulter). For PCR2, barcoded sequencing adapters were appended to the amplicons in a 25 µl reaction using 1 µl of 1:10 diluted PCR1 product under the following conditions: 94 °C for 2 min, 10 cycles of 94 °C for 30 s, 60 °C for 30 s, and 72 °C for 1 min. Bacterial and fungal amplicon pools were combined at a 0.4:0.6 ratio and assessed for quality and quantity using an Agilent 2100 Bioanalyzer prior to sequencing.

### Virus-like particle enrichment and viral DNA and RNA extraction and sequencing

Virus-like particle (VLP) DNA and RNA was enriched for as previously described ^18,35^, with modifications described below. VLPs were extracted from 10 g of soil by three sequential rounds of suspension in 9 mL of protein-supplemented PBS buffer (PPBS - 2% bovine serum albumin, 10% phosphate-buffered saline, 150 mM MgSO_4_) followed by orbital shaking (300 rpm, 4 °C, 10 minutes), and centrifugation (4,000 × g, 4 °C, 10 minutes). Supernatants from the first and second rounds of VLP purification were stored at 4 °C while pellets were subjected to subsequent rounds of suspension, shaking and centrifugation. Supernatants from each aliquot were recombined and passed through two rounds of centrifugation (10,000 × g, 4 °C, 8 minutes) with retention of the supernatant after each round. Supernatant was sequentially filtered through 5 µm and 0.2 µm polyethylsulfone (PES) filters, followed by ultracentrifugation (112,000 × g, 4 °C, 145 minutes) using a 50.2 Ti rotor and an Optima LE-80K ultracentrifuge (Beckman-Coulter Life Sciences). After centrifugation, supernatants were discarded and pellets resuspended in 90 μL of nuclease-free water. VLP concentrates were treated with 10 μL RNase A (ThermoFisher), 10 μL DNase RQ1 and 10 μL DNase buffer (Promega) for 30 minutes at 37 °C. The reaction was inactivated by the addition of 10 μL of DNase stop solution and 100 μL of phenol: chloroform: isoamyl alcohol (24:25:1) with rapid pipetting for efficient mixing. For pre-burn and week 1 samples only, processing was performed both with and without nuclease treatment due to concerns over low DNA yield. Sequencing data from non-nuclease-treated samples were used solely for viral contig discovery to maximise vOTU recovery, but were excluded from all relative abundance analyses.

DNA and RNA were extracted using the AllPrep PowerFecal Pro DNA/RNA extraction kit (Qiagen) according to the manufacturer’s instructions except where noted. Samples were lysed by incubation with 650 μL lysis buffer in powerbead tubes for 10 minutes at 65 °C, followed by 10 minutes of vortexing at maximum speed. Subsequent steps were completed according to manufacturer’s instructions with DNA and RNA being eluted separately in 100 μL of nuclease-free water from their respective columns. An additional on-column DNase treatment was carried out on the RNA columns prior to washing between two washes of C4. DNA was quantified using the Qubit 1x HS DNA quantification assay and RNA was quantified using the Promega Quantifluor RNA quantification assay, with both using the Qubit 4 fluorimeter (ThermoFisher Scientific).

All high-throughput sequencing library preparation was performed by the DNA Technologies & Expression Analysis Core, UC Davis. Due to sequencing budget constraints, one (B) block was randomly selected for exclusion, and virome samples from the remaining three blocks (A, C, and D) were sequenced. DNA virome libraries were prepared using the KAPA DNA HyperPrep Kit (Roche), and 150 bp paired-end sequencing was performed to a target depth of 10 Gbp per library using the Illumina Novaseq X platform. RNA for high-throughput sequencing was treated with 50% dimethylsulfoxide (DMSO) for 90 minutes at 65 °C^74^ to denature double-stranded RNA and RNA secondary structure prior to ribodepletion with a 1:1 ratio of bacterial 5S/16S/23S and yeast QIAseq FastSelect ribodepletion kits (Qiagen). cDNA synthesis and library preparation were then carried out using the KAPA Stranded RNA-Seq Kit (Roche), and 150 bp paired-end sequencing was performed to a target depth of 10 Gbp per library using the Illumina Novaseq X platform.

## Supplementary Figures

**Supplementary Figure S1.**
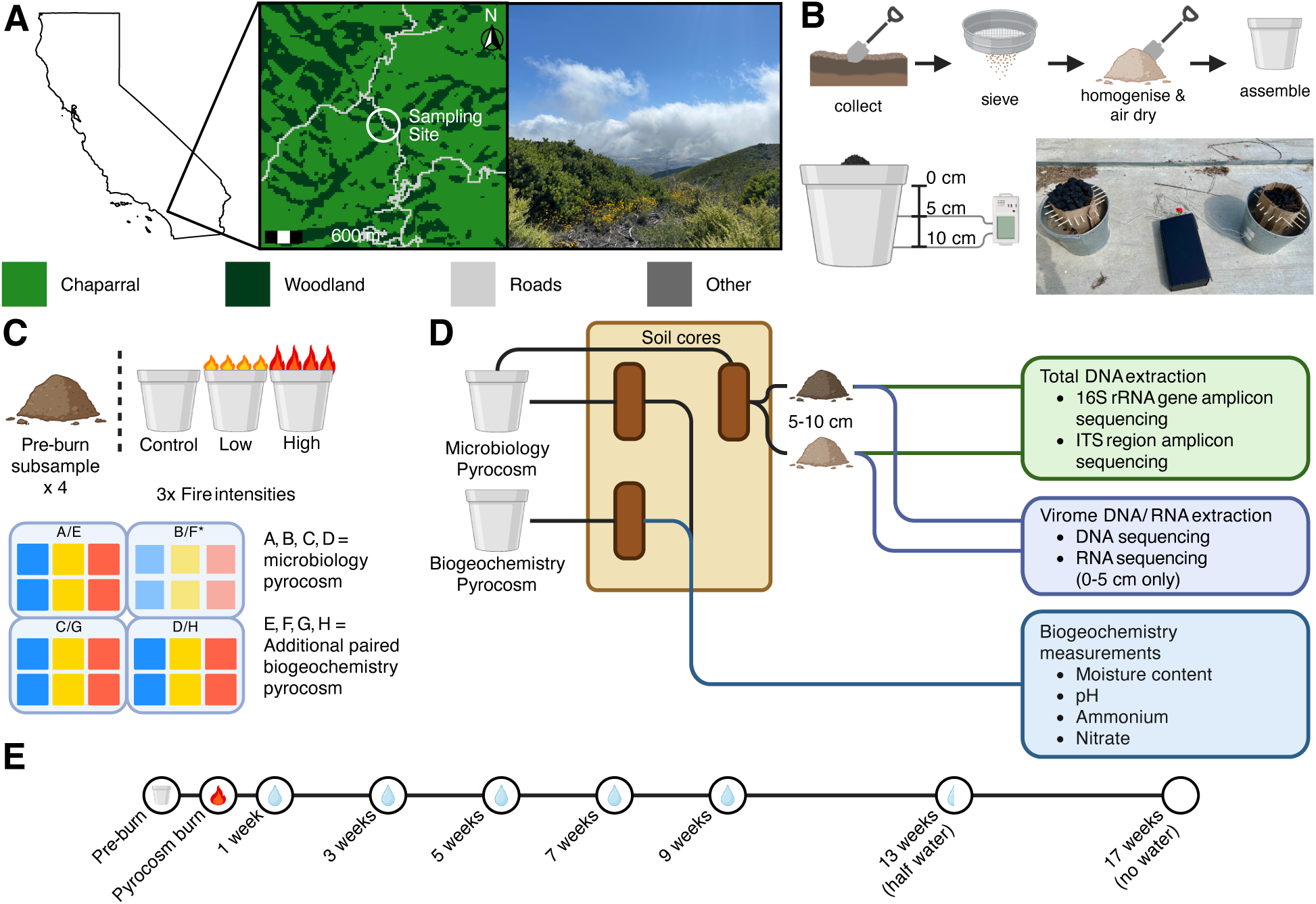
Experimental Design. (A) General and specific map of the soil sampling area. Map data used from LANDFIRE EVT^119^ (B) Soil was sieved to 2 mm, homogenized and air dried prior to pyrocosm construction, including thermocouples at depths of 5 and 10 cm. (C) Treatment types included in the study include Pre-burn technical replicates, Control (no burn), Low intensity burn () and High intensity burn (). (D) At each sampling event, two soil cores were extracted from microbiology pyrocosms A-D, and one core from additional paired biogeochemistry pyrocosms (E-H). (E) Pyrocosms were watered at weeks 1, 3, 5, 7, 9 and 13 (see Supplementary Table S2). Figure created in BioRender.

**Supplementary Figure S2.**
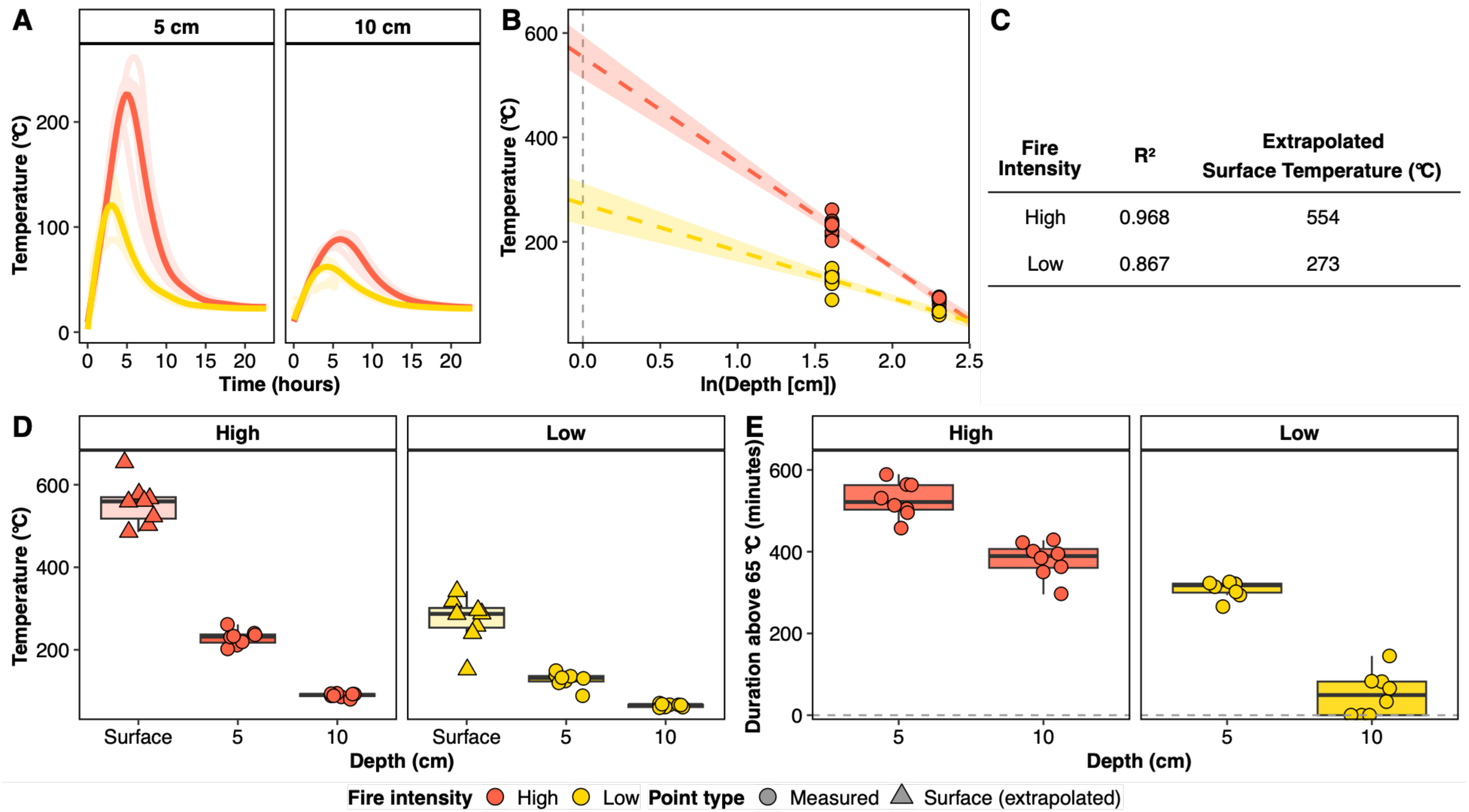
Pyrocosm temperature profiles and extrapolated surface temperatures. (A) Temperature profiles at 5 cm and 10 cm soil depth for Low- and High-intensity pyrocosms. Faint points show individual pyrocosm replicates (n = 8 per intensity); lines represent mean LOESS smooths. (B) Linear regression of peak temperature against the natural log of soil depth used to extrapolate near-surface temperatures. The dashed vertical line indicates ln(depth) = 0, corresponding to 1 cm depth, used as a proxy for the soil surface. (C) Summary statistics for the logarithmic decay models, showing R² values and extrapolated near-surface temperatures for each fire intensity. (D) Peak temperatures recorded at measured depths (5 and 10 cm) alongside extrapolated surface temperatures for each pyrocosm (triangles). (E) Duration of soil exposure above 65 °C at 5 and 10 cm depth. For panels D and E, points represent individual pyrocosm replicates (n = 8 per intensity) and boxes show median and interquartile range.

**Supplementary Figure S3.**
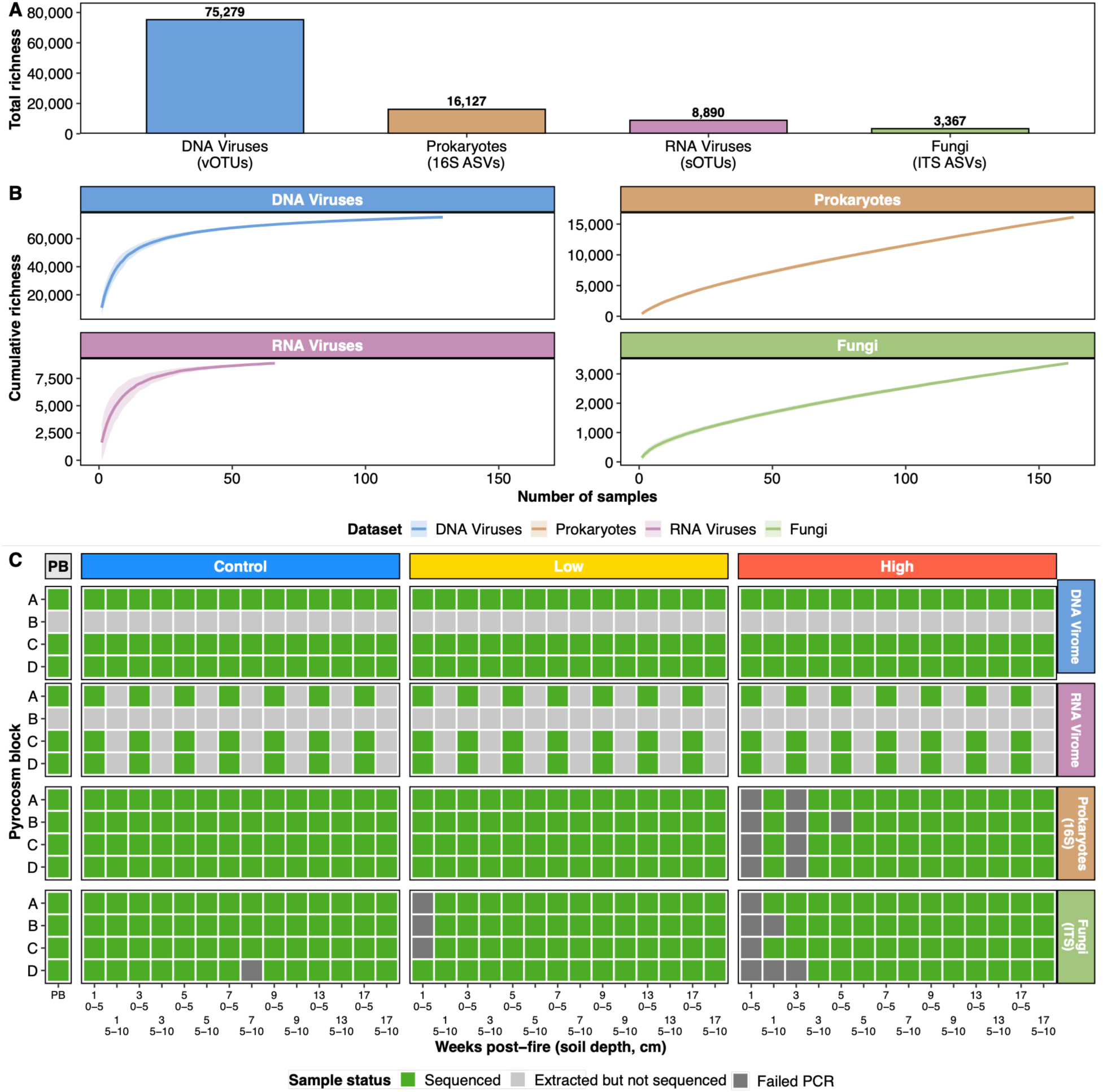
Overview of sequencing datasets generated in this study. (A) Total richness recovered across the four community datasets: DNA viruses (vOTUs), prokaryotes (16S ASVs), RNA viruses (RNA vOTUs), and fungi (ITS ASVs). (B) Species accumulation curves showing the cumulative richness of each dataset as a function of the number of samples added in random order (n = 99 permutations); ribbons show ±1 SD. Note the independent y-axes across panels. (C) Sampling completeness heatmap showing sequencing success across all pyrocosm blocks, fire intensities, timepoints, and soil depths. Green tiles indicate successfully sequenced samples; pink tiles indicate missing samples due to unsuccessful PCR amplification. Replicate B from both virome datasets and 5-10 cm RNA viromes were not sequenced due to budget constraints but retained for amplicon-based datasets (16S and ITS). PB = pre-burn.

**Supplementary Figure S4.**
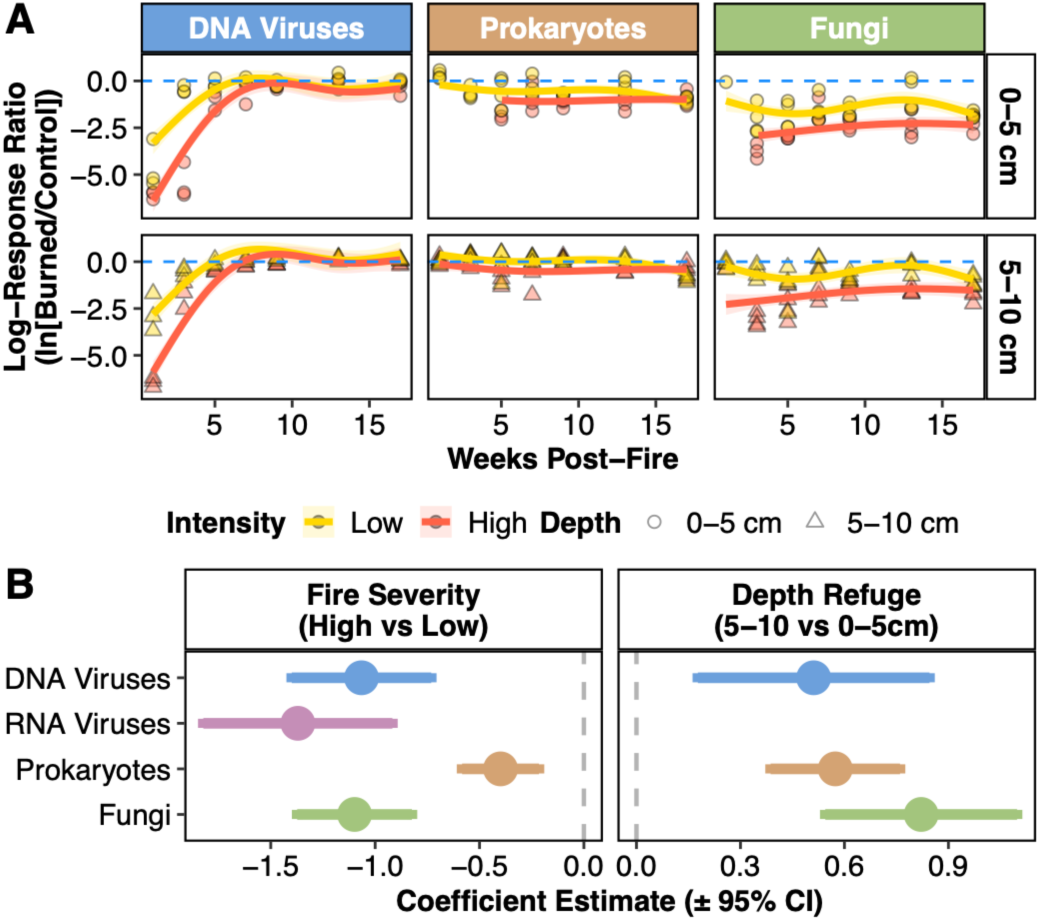
Fire intensity and depth effects on post-fire richness recovery across community types. (A) Log-response ratios (lnRR, ln[Burned/Control]) of species richness across DNA viruses, prokaryotes, and fungi, separated by soil depth (0–5 cm and 5–10 cm) and fire intensity (Low, High). Solid lines represent GAM fits with 95% confidence intervals. RNA viromes were sequenced from 0–5 cm only and are therefore excluded. (B) GAM coefficient estimates (± 95% CI) for fire intensity (High vs. Low intensity) and depth refuge (5–10 cm vs. 0–5 cm) effects on richness recovery. RNA viruses shown only for High vs Low. Dashed vertical line indicates no effect; points left of zero indicate suppression of richness, points right of zero indicate buffering relative to the reference level.

**Supplementary Figure S5.**
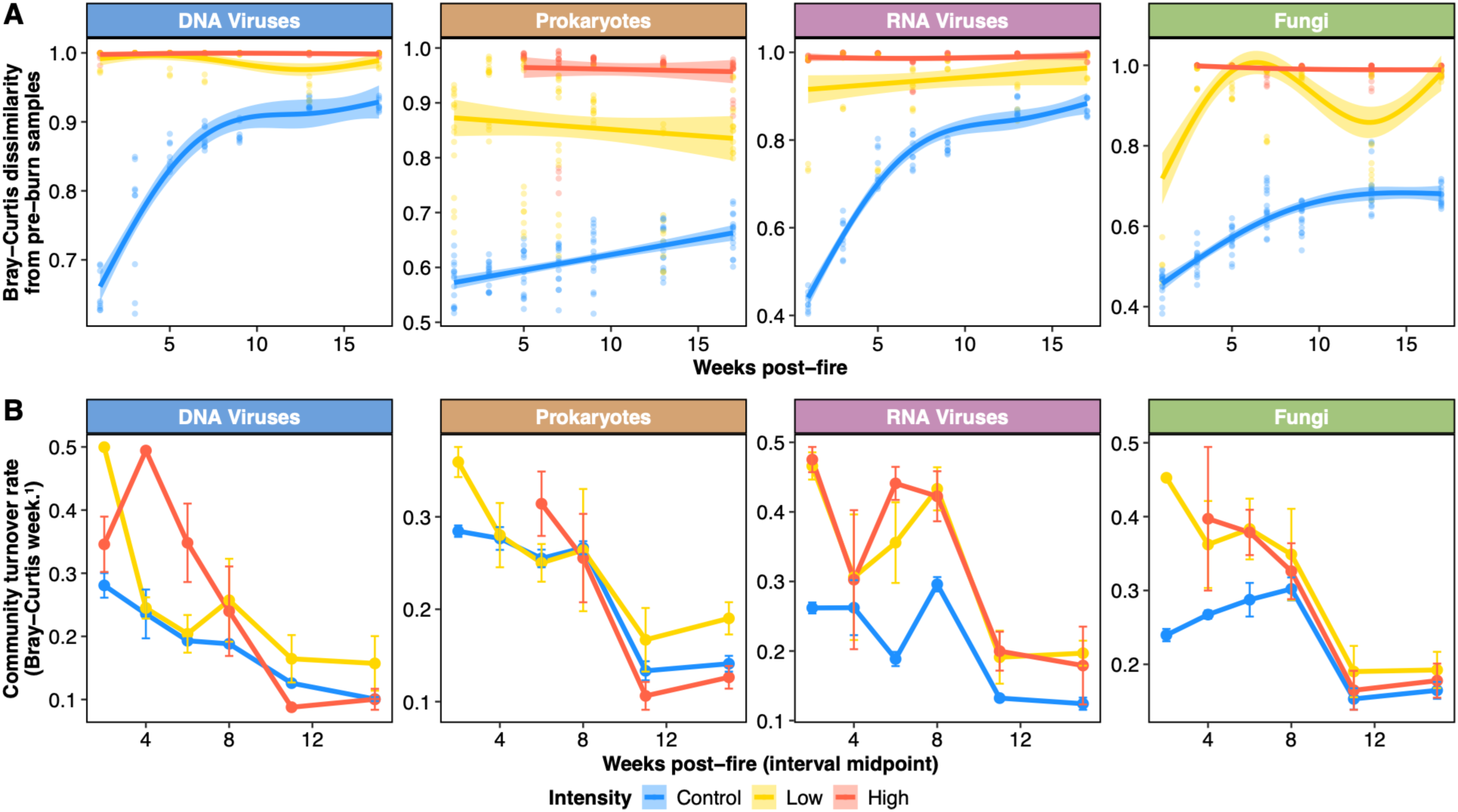
Changes in beta diversity over time. (A) Bray-Curtis dissimilarity between timepoints and pre-burn samples in surface layer samples (0-5 cm). Points represent individual samples, Lines represent GAM smooths (thin-plate regression spline, k = 4) with 95% confidence intervals. (B) mean speed of change in beta diversity, calculated as Δ ***Bray*** −***Curtis Dissimilarity*** ÷ Δ ***Time*** for two consecutive timepoints. Points plotted at the mid-point between timepoints.

**Supplementary Figure S6.**
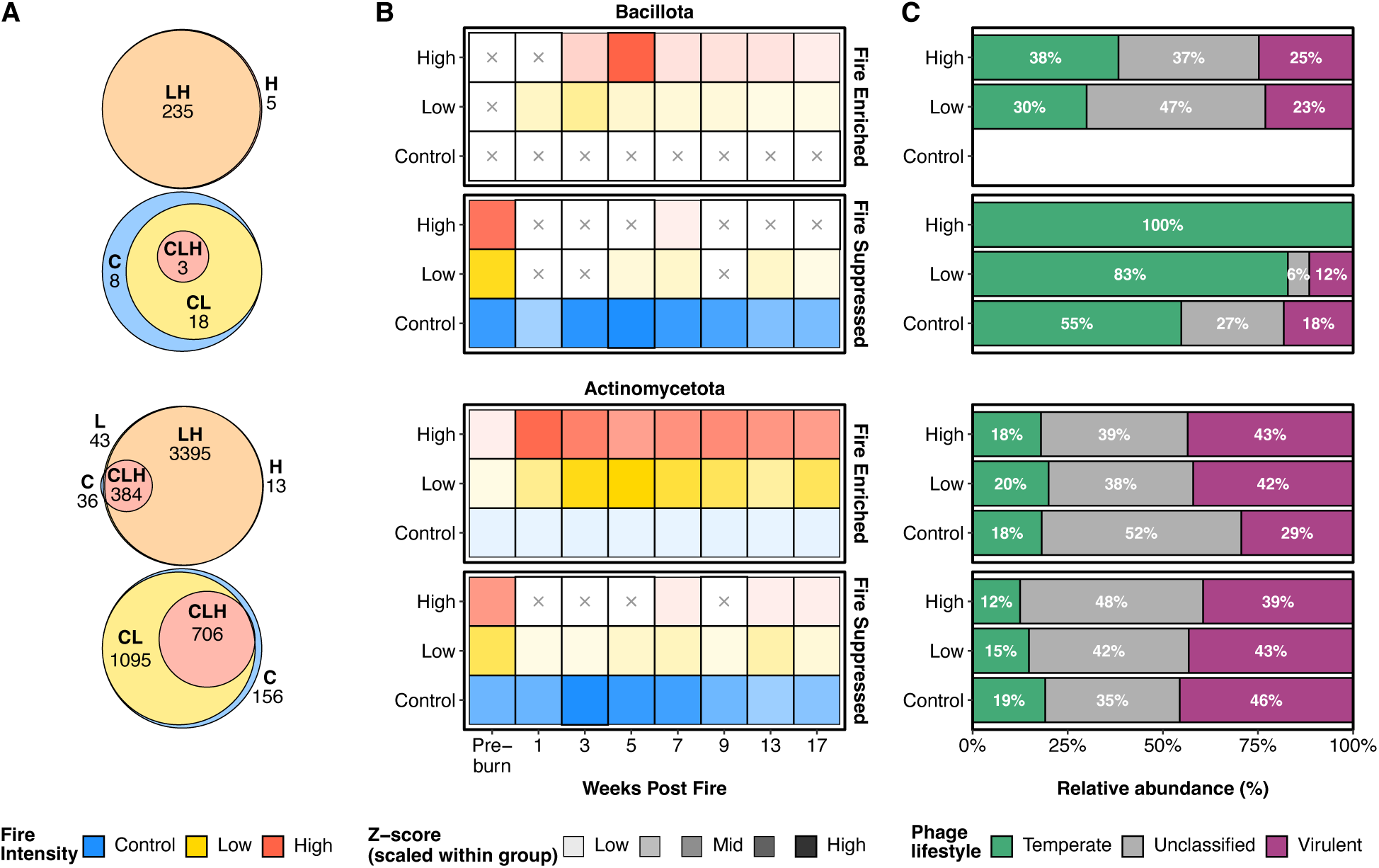
Succession patterns in fire-enriched and fire-suppressed vOTUs predicted to infect Bacillota (top) and Actinomycetota (bottom). (A) Euler diagrams illustrating the overlap of vOTU richness (both depths combined) between post-fire intensities (Control (C), Low (L), High (H)) for putative *Bacillota*-infecting phages (top) and *Actinomycetota*-infecting phages (bottom). To improve visual clarity, intersections with fewer than 10 vOTUs are not displayed for putative *Actinomycetota*-phages. Numbers indicate vOTUs detected in each region. Region labels indicate the treatments in which vOTUs were detected, where C is control, L is low intensity and H is high intensity. Region colours are blends of the treatment colours shown in the legend. (B) Temporal dynamics of fire-responsive viral guilds (0-5 cm depth only). Heatmaps show the standardized relative abundance (mean z-score) of phages classified as “Fire Enriched” or “Fire Suppressed”. White tiles with ‘x’ marks indicate timepoints where the specific guild was not detected. (C) Shift in predicted phage lifestyles (both depths combined). Relative percentage of predicted lifestyle (Virulent, Temperate, or Unclassified) for phages predicted to infect *Bacillota* (top) and *Actinomycetota* (bottom) across fire intensities.

**Supplementary Figure S7.**
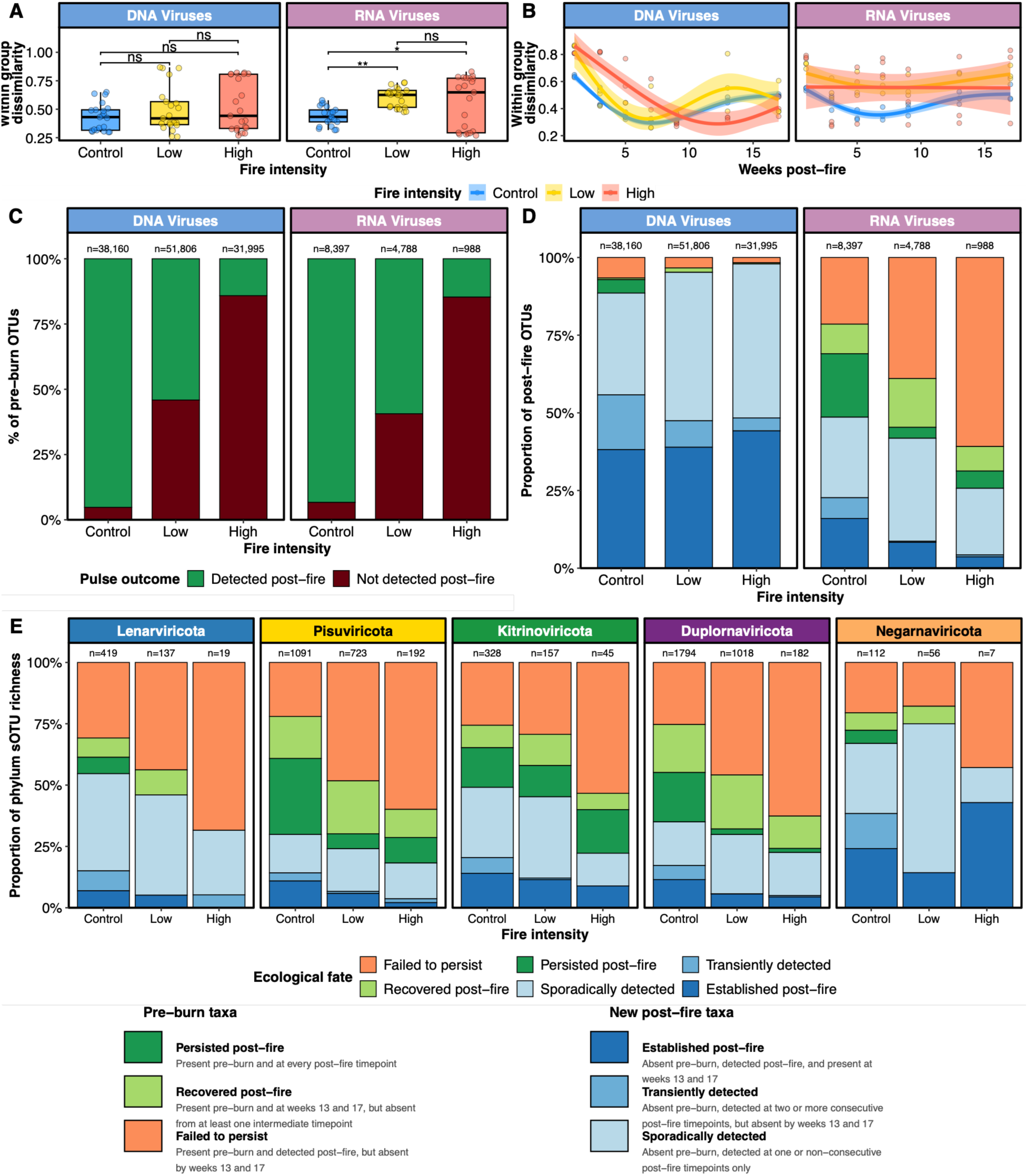
**Fire-induced stochasticity and divergent ecological fates in DNA and RNA viral communities.**(A) Within-group beta dissimilarity (distance to centroid in Bray-Curtis ordination space) for DNA and RNA viral communities across fire intensity treatments. Boxplots show the interquartile range with individual samples overlaid as jittered points. Significance brackets indicate pairwise contrasts from linear mixed models with replicate as a random effect (Tukey-adjusted; *p < 0.05, **p < 0.01, ns = not significant). (B) Temporal dynamics of within-group beta dissimilarity across the 17-week experiment. Points represent individual samples; lines represent GAM smooths (k=4) with 95% confidence intervals. (C) Proportion of the pre-burn OTU pool detected and not detected across post-fire timepoints, for DNA and RNA viral communities under each fire intensity treatment. Total pre-burn OTU richness per treatment is shown above each bar. (D) Ecological fate composition of the post-fire OTU universe for DNA and RNA viral communities. Bars represent the proportion of post-fire-detected OTUs assigned to each fate category. Total post-fire OTU richness per treatment is shown above each bar. (E) Phylum-level ecological fate composition for RNA viral communities. Strip colors correspond to RNA viral phyla as in Figure 4. Total RNA vOTU richness per phylum per intensity treatment is shown above each bar. Ecological fate categories are defined in the lower panel.

**Supplementary Figure S8.**
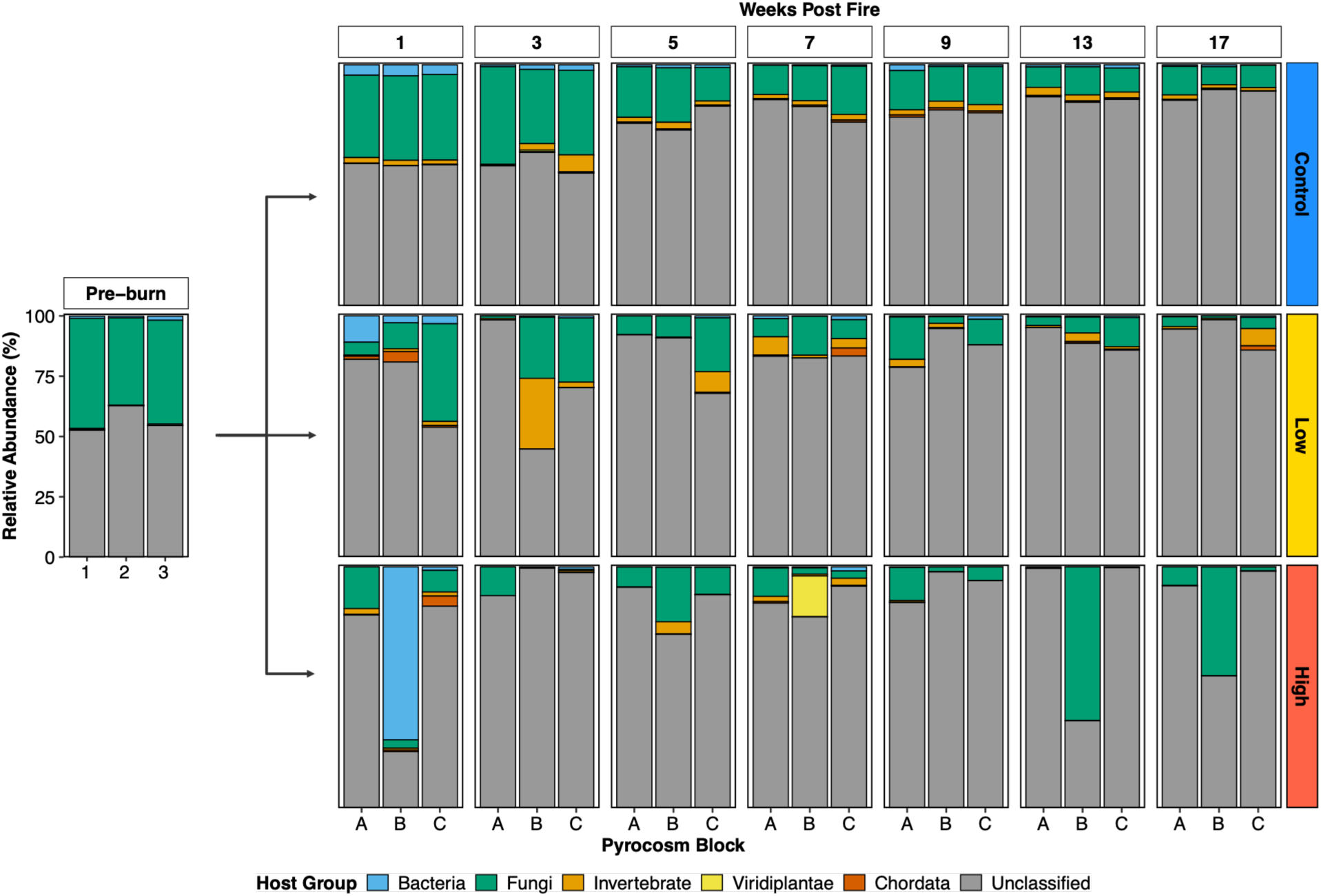
RNA viral relative abundance grouped by host prediction. Stacked bar charts showing the relative abundance of predicted host groups within the RNA virome across pyrocosm blocks (A, B, C) and post-fire timepoints (1–17 weeks) for Control, Low-intensity, and High-intensity fire treatments. Pre-burn community composition is shown in the left panel for reference, with arrows indicating the transition to post-fire communities. Host group assignments were made using RNAVirHost v1.0.5. Strip colours on the right indicate fire intensity treatment. Each bar represents an individual pyrocosm replicate.

